# Molecular grammar tunes nucleic acid hybridization in biomolecular condensates

**DOI:** 10.64898/2026.12.21.775713

**Authors:** Iris B. A. Smokers, Aleid N. L. Vogels, Merlijn H. I. van Haren, Marco J. F. van den Hout, Matteo Boccalini, Anne J. E. Geurts, Fatma Z. Mihoubi, Simran Dhanwantri, Mia Cowley, Alessandro Barducci, Claudia Bonfio, Evan Spruijt

**Author notes:** These authors contributed equally (Aleid N. L. Vogels, Merlijn H. I. van Haren).

## Abstract

Biomolecular condensates are associated with a range of functions involving nucleic acids, such as DNA damage repair, ribosome biogenesis, RNA splicing and initiation of transcription – processes that involve defined hybridization states of the nucleic acids. How the molecular grammar of the condensate proteome impacts the local stability of different nucleic acid hybridization states remains poorly understood. In this work, we combine a FRET-based nucleic acid hybridization assay with modular peptide-based model condensates to unravel how the condensate amino acid composition impacts nucleic acid hybridization. While most condensates destabilize both DNA and RNA duplexes, charge-dense condensates can stabilize DNA duplexes, especially when they are lysine-rich, but not RNA duplexes. Duplex stability can be gradually modulated by changing the fraction of charged to aromatic residues. Bioinformatic analysis of condensate-forming intrinsically disordered proteins further indicates a direct link between the protein molecular grammar and cellular functions of their condensates involving defined hybridization states, which we validate by reconstitution and FRET microscopy of representative condensates. These findings suggest that life may have optimized the amino acid composition of biomolecular condensates to tune nucleic acid hybridization towards specific functions.

## Introduction

Biomolecular condensates are phase-separated cellular bodies that regulate a range of cellular functions, many of which involve nucleic acids.^1^ The nucleolus coordinates ribosome biogenesis, while other condensates mediate DNA damage repair,^2^ RNA splicing^3,4^ and transcription initiation.^5,6^ These functions often require dynamic switching between hybridization states of the nucleic acids. For example, ribosome biogenesis in the nucleolus involves folding of pre-ribosomal RNA into preribosomes,^7^ while at transcription superenhancer sites, DNA duplexes have to be destabilized, and DNA-RNA hybrids initiated.^5,6^ To understand how the condensate microenvironment affects these processes, it is essential to look into the energy landscape of nucleic acid hybridization inside condensates.

How biomolecular condensates impact processes that take place inside highly depends on their composition. Biomolecular condensates can be formed via a wide range of interactions between intrinsically disordered regions (IDRs) of phase-separating proteins, including charge-charge, cation-π, π-π, dipolar and hydrogen bonding interactions and the hydrophobic effect. The type of interactions that dominates within a condensate depends on the amino acid composition of the phase-separating proteins and will directly influence both the uptake of and interaction with guest molecules, such as nucleic acids, and the local microenvironment inside the condensates, which can locally alter reaction thermodynamics.^8^ Considering that condensates are characterized by distinct molecular grammars,^9–12^ we hypothesize that condensate grammars can be used to modulate nucleic acid hybridization.

Some recent studies have reported a destabilization of nucleic acid duplexes in selected biomolecular condensates. In vitro reconstituted CAPRIN1 IDR^13^ or Ddx4 IDR condensates^14^ destabilize both dsDNA and dsRNA, and Ddx4 IDR^15^ and FUS IDR condensates^16^ destabilize G-quadruplexes.^14^ Short peptide-based condensates have been shown to destabilize short RNA duplexes,^17^ an effect that was enhanced in multiphase architectures.^18^ Atomistic simulations have further provided molecular insight into the destabilization of RNA secondary structure in peptide-based condensate environments.^19^ In vivo studies using NMR, fast relaxation imaging and RNA structure profiling further imply that cellular proteins could alter RNA structure, including G-quadruplexes and i-motifs,^20–22^ while rRNA structures were on average destabilized in the GC-phase of the nucleolus^23^ and paraspeckles had no significant effect on CAG repeat hairpin folding in nuclear speckles.^24^ Although these condensates generally seem to destabilize nucleic acid duplex structures, the influence of the condensate grammar was never directly investigated and a large parameter space of sequence grammars remains unexplored.

In this work, we employ peptide-based condensates as a modular model system with tuneable molecular grammar to unravel how the condensate amino acid sequence grammar impacts the nucleic acid hybridization equilibrium. Using a FRET-based microscopic assay, we test the effect of different types of model condensates on the local duplex stability of dsDNA, dsRNA and a DNA-RNA hybrid. We find that the molecular grammar of the peptides or proteins that make up the condensates is an important determinant for the stability of nucleic acid duplexes inside the condensates. Most condensate grammars destabilize duplexes, especially when they are enriched in aromatic residues.

However, charge-dense heterotypic condensates stabilize duplexes, especially when the condensates are rich in lysines. This stabilization effect is significantly stronger for dsDNA than for dsRNA, and in many cases, dsRNA is actually mildly destabilized in the same heterotypic condensates that stabilize DNA compared to the surrounding solution. Leveraging these insights, we engineered condensates that enable precise, tunable control of duplex stability from almost fully hybridized to fully dissociated. Furthermore, peptides enriched in both aromatic and positively charged residues stabilize duplexes in solution but destabilize them within condensates, revealing a condensation-dependent switching of hybridization behaviour.

We generalize our findings to biological condensates by analysing condensates with defined functions involving single-stranded, double-stranded or folded nucleic acids. We identified a strong correlation between lysine-rich intrinsically disordered regions and functions involving double-stranded or folded nucleic acids, whereas condensates associated with single-stranded nucleic acids are generally lysine-poor and enriched in aromatic residues. Measurements in reconstituted condensates support this relationship, suggesting that biology may have evolved condensate composition to regulate local nucleic acid hybridization for specific functions. In addition, our findings may help explain how RNA and DNA evolved for different functions inside condensate compartments in primitive cells.

## Results

### Condensate sequence grammar dictates local nucleic acid duplex stability

To dissect the effect of the condensate microenvironment on nucleic acid hybridization state, we labelled complementary DNA and RNA decamers with a Cy3/Cy5 FRET pair, for which the quantum yield was shown not to be significantly affected by either complex coacervates or Ddx4 condensates,^14,18^ and measured the corrected FRET efficiency (Figure 1a). These nucleic acid sequences exist in an equilibrium between a single-stranded state, in which the complementary strands are separated and the FRET efficiency is low, and a linear double-stranded duplex state, in which the complementary strands are hybridized and the FRET efficiency is high. Destabilization of the double-stranded (ds) duplex or stabilization of the single-stranded (ss) state can lead to a shift in the equilibrium and corresponding change in FRET efficiency.

**Figure 1:**
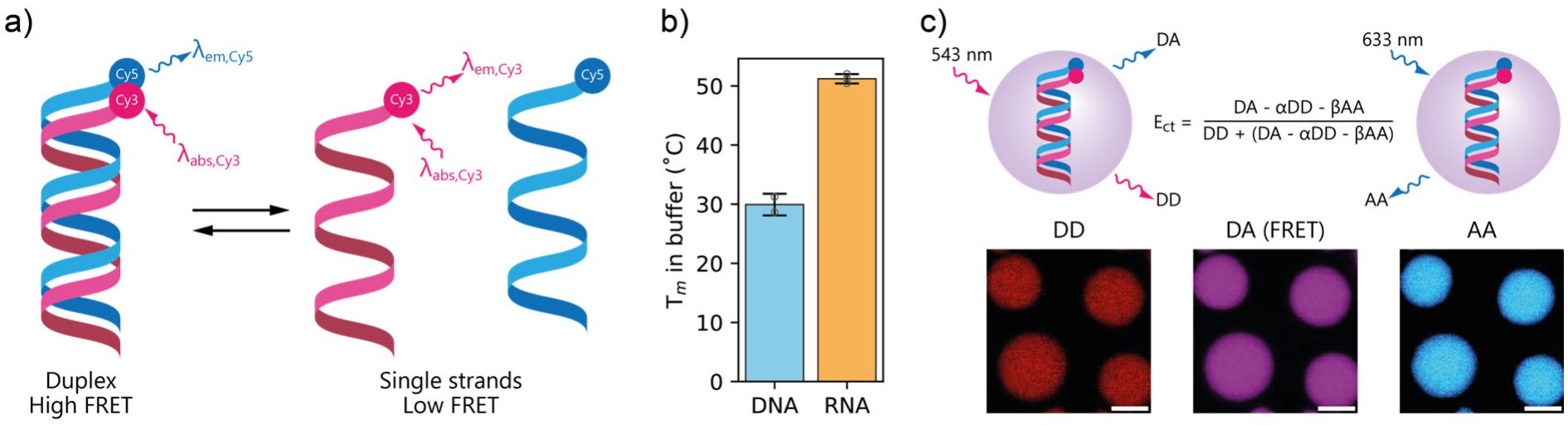
FRET assay for tracking nucleic acid hybridization. **a)** Schematic illustration of the equilibrium between hybridization of Cy3/Cy5-labelled nucleic acids leading to high FRET efficiencies, and dehybridization leading to low FRET efficiencies. **b)** Melting temperature of the 10-mer DNA and RNA duplexes used in this study, as measured by UV-Vis melting curves (Supplementary Figure 1). **c)** Measurement of corrected FRET efficiency inside model peptide condensates by confocal fluorescence microscopy. Scale bar is 5 μm.

In buffer, dsRNA is typically more stable than dsDNA, due to a slower duplex denaturation rate.^25^ In line, we observe a higher melting temperature (T_m_) for the RNA duplex (51.2 °C) than for the DNA duplex (29.9 °C, Figure 1b), and concomitant higher corrected FRET efficiency (Figure 2c,d). dsRNA typically adopts an A-form, while dsDNA adopts a B-form, which has a different base stacking, sugar puckering and a slight difference in hydrogen bond strength,^26–30^ which affect the equilibrium between the single-stranded and double-stranded state.

**Figure 2:**
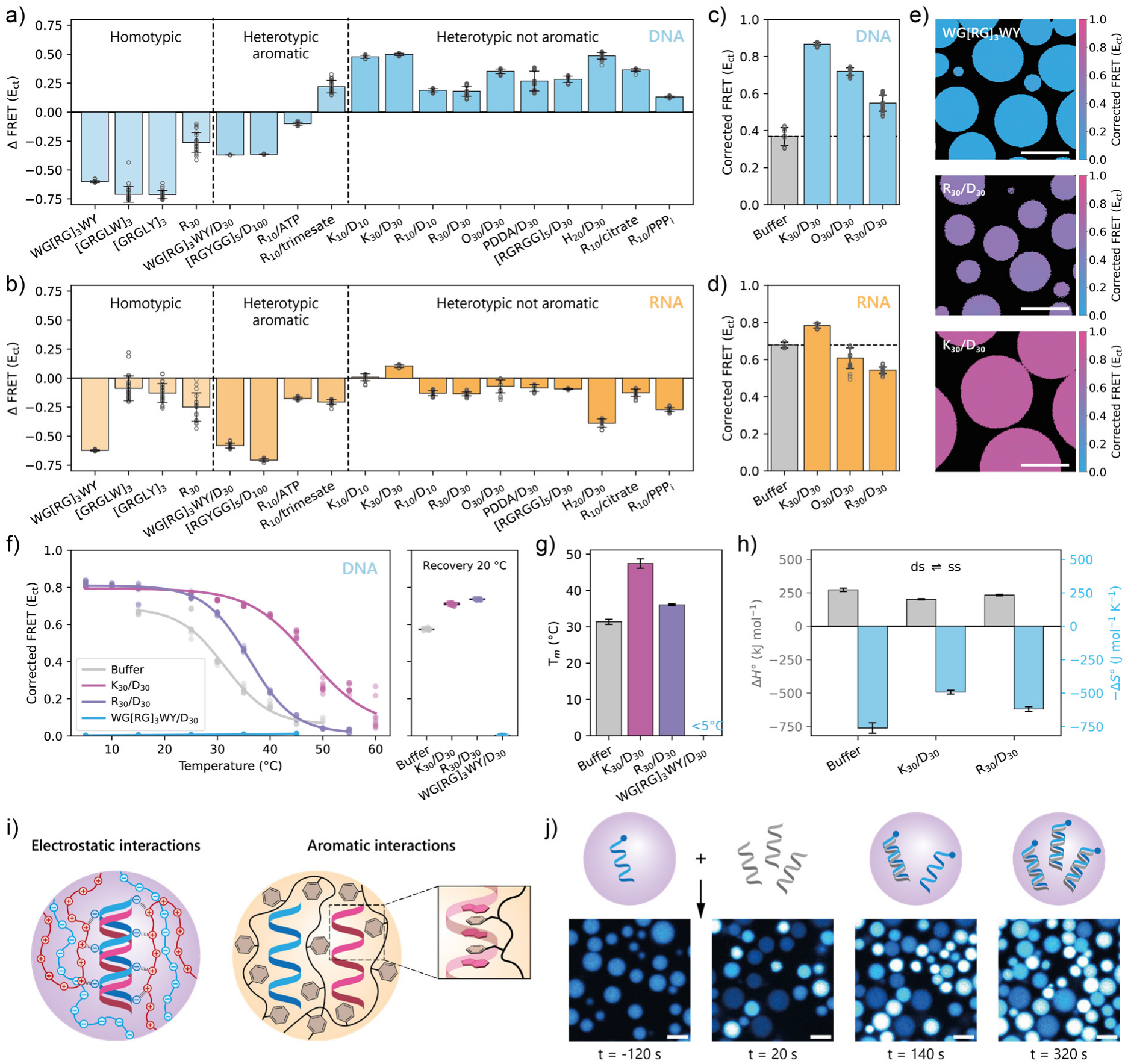
Condensate molecular grammar dictates DNA and RNA duplex stability. **a-b)** Difference in corrected FRET (ΔFRET) of **a)** 10-mer DNA and **b)** RNA in a variety of condensates with different grammars compared to its respective corrected FRET in buffer. Typical samples were prepared with 0.1 μM of both nucleic acid strands, 10 mM (monomer-based) of each peptide, 15 mM NaCl and 0.5 mM MgCl_2_ in 10 mM Tris pH 8.0. **c-d)** Corrected FRET efficiency of **c)** 10-mer DNA and **d)** RNA inside buffer and lysine-rich, ornithine-rich and arginine-rich condensates. **e)** Corrected FRET efficiency per pixel in microscopy images of 10-mer RNA in WG[RG]_3_WY, R_30_/D_30_ and K_30_/D_30_ condensates. The dilute phase has fluorescence intensities below the noise limit, pixels below this fluorescence intensity threshold are coloured black. Scale bar is 10 µm. **f)** Left: corrected FRET efficiency of 10-mer DNA inside condensates or in buffer as a function of temperature, fitted with a sigmoidal curve to obtain the melting temperature. Right: recovered FRET intensity at 20 °C after the temperature ramp, showing that the decrease in FRET signal at higher temperature is not due to degradation of the nucleic acids. **g)** Melting temperatures (T_m_) of 10-mer DNA in different condensates. Error bars represent the 95% confidence interval of the fit. **h)** Apparent enthalpy and entropy change associated with DNA 10-mer dehybridization in different condensate environments, obtained through Van ’t Hoff analysis (Supplementary Figure 4). Error bars represent standard errors of the fit. **i)** Proposed mechanism for stabilization of dsDNA by heterotypic condensates and destabilization of nucleic acid duplexes by aromatic condensates. **j)** Addition of unlabelled complementary DNA to K_30_/D_30_ condensates with Cy5-DNA 10-mer increases total nucleic acid uptake, by favourable uptake of the duplex. Scale bar is 5 µm.

To find out how condensates affect this equilibrium, we used peptide-based condensates as a model system with highly modular yet tuneable chemistries. Variations in peptide sequence features can easily be incorporated and investigated and confounding factors such as complex sequences and secondary structure formation are largely absent. We tested both heterotypic peptide condensates (complex coacervates) and homotypic peptide condensates (simple coacervates). We selected systems with different cation types (guanidiniums in [RGRGG]_5_ and R_n_, primary amines in K_n_ and O_n_, quarternary amines in PDDA and an imidazolium cation in H_20_), different anion types (carboxylic acids in D_n_ and citrate and phosphates in PPP_i_ and ATP), different backbones (peptide, synthetic polymer and nucleic acid), different aromatic groups (tyrosine, tryptophan and nucleobases), charge density and lengths ranging from small molecules to long polypeptides, to cover the diversity of molecular grammars encountered in condensates in biology.

We measured the corrected FRET efficiency inside condensates and in buffer using confocal microscopy (Figure 1c). To compare between condensate systems that require different buffers, we report a ΔFRET = FRET_condensate_ – FRET_buffer_ for each system. A positive ΔFRET indicates that condensates stabilize the nucleic acid duplex, while a negative ΔFRET indicates destabilization of the duplex. From the sequence features and effect on FRET efficiency, we can discern three categories with distinct properties: i) homotypic condensates where π-π and cation-π interactions and the hydrophobic effect are the major modes of interaction; ii) heterotypic condensates with aromatic moieties, where π-π, cation-π and base-pairing interactions play a role, but also charge-charge interactions; iii) heterotypic condensates without aromatic moieties, where the major mode of interaction is charge complexation. Both heterotypic condensates with aromatic moieties and homotypic condensates generally decrease the FRET efficiency of DNA and RNA duplexes (Figure 2a,b,e; Supplementary Figure 2,3). The peptides that form these condensates can have π-π and cation-π interactions with the nucleobases of single-stranded nucleic acids, which destabilizes the base-paired state through disruption of base-stacking interactions (Figure 2i). The strongest destabilization and lowest corrected FRET efficiencies (Supplementary Figure 3) were observed for homotypic WG[RG]_3_WY, [GRGLW]_3_ and [GRGLY]_3_ condensates, likely because they have the highest density in aromatic residues. WG[RG]_3_WY/D_30_ condensates lowered the melting temperature by over 25 °C (Figure 2f,g; Supplementary Figure 5 for bulk DSC measurements). This result opposes a general crowding mechanism, which would stabilize duplexes.^31^ We observed the same trends for the different categories using a different FRET or quencher pair, indicating that the aromatic condensates do not simply quench the FRET donor or acceptor (Supplementary Figure 6,7).

Surprisingly, we observe that heterotypic condensates without aromatic moieties generally stabilize DNA duplexes, while they mildly destabilize RNA duplexes (Figure 2a,b,e; Supplementary Figure 2,3). DNA/RNA hybrids, which adopt an intermediate conformation between the A- and B-form of dsRNA and dsDNA, respectively,^30^ show an intermediate effect (Supplementary Figure 8). The stabilization of DNA duplexes is most pronounced in lysine-rich condensates, such as K_30_/D_30_ where the corrected FRET efficiency of DNA increased from 0.37 in buffer to 0.87 in the condensates, equivalent to an increase in melting temperature of 16 °C, which is mostly caused by a less favourable change in entropy for dehybridization inside the condensates (Figure 2f,g,h; Supplementary Figure 5 for bulk DSC measurements). A similar stabilizing effect is also observed for other cationic amino acids residues such as arginine and ornithine. The effect is strongest for the primary amines lysine and ornithine (Figure 2c,d,e), which only have charge-charge interactions with the nucleic acid backbone (Figure 2i), while arginine has a mild stabilizing effect (ΔT_m_ = 5 °C), most likely due to its ability to also form π-π interactions and stronger cation-π and hydrogen bonding interactions with the nucleobases in the single-stranded state.^32,33^ These results match observations by Olins et al. that in dilute solution, polylysine is more effective than polyarginine at stabilizing dsDNA against thermal denaturation.^34,35^ Control experiments show that the grammar-dependent effect on linear DNA and RNA duplex stability is independent of nucleic acid sequence and length (Supplementary Figure 9-11), that it is specific to complementary strands (Supplementary Figure 12), and not influenced by order of addition during sample preparation (Supplementary Figure 13), saturation of the FRET signal for RNA (Supplementary Figure 14), or by differences in nucleic acid uptake that might push the local equilibrium towards more single or double-stranded state (Supplementary Figure 15-17), showing that the effect on duplex stability is caused by the condensate molecular grammar.

At thermodynamic equilibrium, a shift in the hybridization equilibrium towards dsDNA is equivalent to favourable interactions with dsDNA or an increased uptake of dsDNA over ssDNA. Correspondingly, we observe that when non-labelled complementary DNA strands are added to K_30_/D_30_ condensates that are incubated with Cy5-DNA, the total uptake of Cy5-DNA increases, due to preferential uptake of the dsDNA (Figure 2j, Supplementary Figure 18).

A differential effect of condensates on DNA and RNA stability has not been observed before, and suggests that cells could use condensate grammar to enhance DNA duplex stability while limiting unwanted RNA secondary structure formation.

### Aromatic condensates destabilize duplexes by preferential interaction with the single-stranded state

To identify the molecular mechanisms underlying the differential effects of condensate grammars on nucleic acid duplex stability, we performed explicit-solvent all-atom MD simulations of DNA and RNA, in both duplex and single-stranded state, in solutions mimicking heterotypic K_5_/D_5_ and R_5_/D_5_ and homotypic WG[RG]_3_WY condensate environments. We probed peptide-nucleic acid interactions in the condensate environment (Figure 3a), and found that R_5_ and WG[RG]_3_WY establish substantially more contacts with both single- and double-stranded nucleic acids than K_5_. The negatively charged aspartic acid exhibits only limited interactions with the nucleic acids (Supplementary Figure 19).

**Figure 3:**
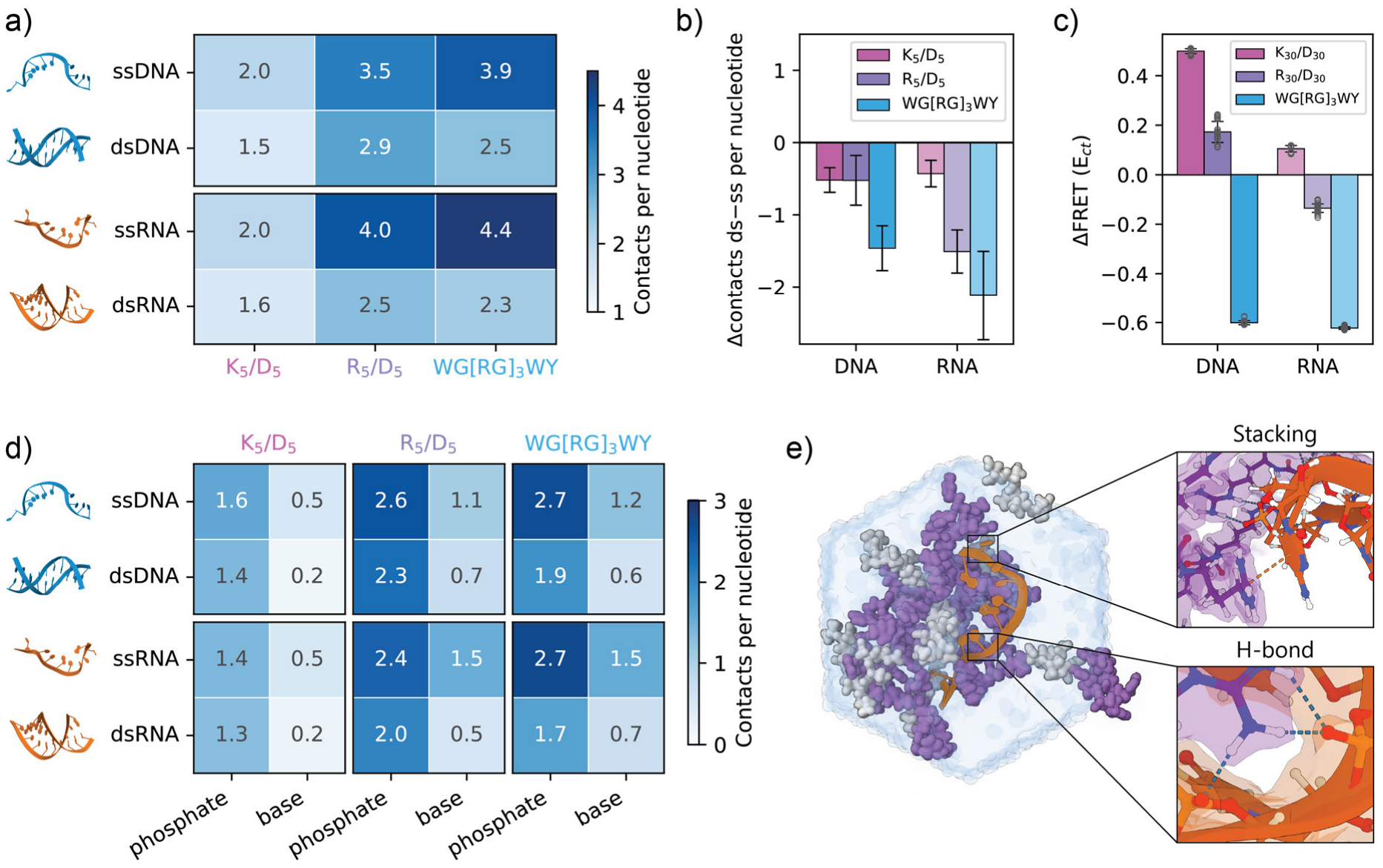
Atomistic MD-simulations probing interactions with nucleic acids inside the condensates. **a)** Total number of contacts between nucleic acids and positively charged peptides observed during the final 500 ns of simulation for ssDNA, dsDNA, ssRNA and dsRNA in K_5_/D_5_, R_5_/D_5_ and WG[RG]_3_WY condensates. Contacts are normalized per nucleotide; the single-stranded state has 10 nucleotides, the double-stranded state has 20. **b)** Difference in number of nucleic acid-peptide contacts per nucleotide between the double-stranded and single-stranded state. Error bars represent the standard error of the mean. **c)** Experimental ΔFRET values for the systems studied using MD-simulations. **d)** Number of contacts at the phosphate and base subunits, normalized per nucleotide. **e)** Representative snapshots of the simulation box for ssRNA in R_5_/D_5_ condensates, highlighting stacking interactions with the nucleobase and hydrogen-bonding interactions with the phosphate.

To quantify the preference of each condensate environment for the single-stranded or duplex state, we computed the differential contact number Δcontacts = N_interactions,ds_ − N_interactions,ss_ (Figure 3b). The preferential interaction with the single-stranded state is most pronounced for WG[RG]_3_WY and least pronounced for K_5_, with comparable values for DNA and RNA. Notably, R_5_ shows a strong preference for the single-stranded state of RNA, but a much weaker preference for that of DNA. These results directly match the differential effect on DNA and RNA duplexes we observed experimentally for these systems (Figure 3c). The differential effects of R_5_/D_5_ condensates on DNA and RNA duplex stability arise primarily from interactions with the nucleobases. These interactions are more pronounced for RNA (Δds-ss = −1.0) than for DNA (Δds-ss = −0.4) (Figure 3d, Supplementary Figure 20), and can be attributed to hydrogen-bonding and stacking interactions (Figure 3e, Supplementary Figure 21), consistent with crystal-structure-based analyses by Wilson et al., which reported more frequent π-interactions in RNA-protein than in DNA-protein complexes.^36^ WG[RG]_3_WY additionally displays fewer contacts with the phosphate groups in the double-stranded state, which potentially promotes further duplex dehybridization.

In contrast to the other condensate environments, K_5_ appears largely unable to establish long-lived interactions with nucleobases, interacting predominantly with the phosphate backbone (Supplementary Figure 22). Consequently, the greater solvent exposure of nucleobases in the single-stranded state does not translate into the same extent of favourable peptide-nucleobase interactions observed in other condensate environments. This limited propensity to interact with single-stranded nucleic acids is consistent with the greater duplex stability observed experimentally in lysine-rich condensates. While our simulations do not directly address changes in duplex stability relative to buffer, they provide a molecular rationale for the differential effects of condensate composition on nucleic acid hybridization: condensates that preferentially interact with single-stranded nucleic acids shift the equilibrium towards dehybridization, while condensates that do not establish long-lived interactions with nucleobases effectively stabilize duplexes.

The destabilization of duplexes by condensates containing aromatic residues and selective stabilization of dsDNA by heterotypic condensates containing cationic residues is a broad guideline to understand the influence of condensate grammar on nucleic acid stability. However, the peptide sequence specifics allow for more fine control over the relative stability of DNA and RNA duplexes. We highlight three examples that illustrate how control over condensate grammar at residue level can be used to shape the energy landscape of DNA and RNA duplexes.

### A minimal positive charge density is required for duplex stabilization

The different effect of heterotypic and homotypic condensates on duplex stability likely indicates that there is a minimal linear or volumetric positive charge density requirement for stabilization of nucleic acid duplexes. When lowering the linear charge-density on the polycation from K_30_ to [KG]_15_ or [KGG]_10_, we observe a decrease in FRET efficiency (Figure 4a,b), corresponding to a weakening of the stabilization effect of the condensates. However, in all cases, the condensates remain stabilizers of DNA duplexes, and we do not observe a switch to destabilization compared to buffer. By contrast, we observe a significant drop in FRET efficiency for condensates prepared with an excess of long polyanion (K_10_/D_30_ in a 1:2 ratio), compared to charge-balanced K_10_/D_10_ and K_30_/D_30_ condensates (Figure 4c,d), concomitant with a change in condensate ζ-potential from positive to negative.^37^ These results show that free positive charges inside the condensate are crucial for the duplex stabilization effect. In buffer, we observe that K_n_ and R_n_ peptides all stabilize duplexes, both of DNA and RNA, while the D_n_ peptides have no significant effect (Supplementary Figure 23). We can therefore conclude that the stabilizing effect on nucleic acid duplexes by condensates is dependent on peptide sequence and will be strongest inside condensates with sufficient positive charge density. Moreover, the differentiation between DNA and RNA under our measurement conditions is an emergent property of the condensates that is not observed with any of the condensate components separately.

**Figure 4:**
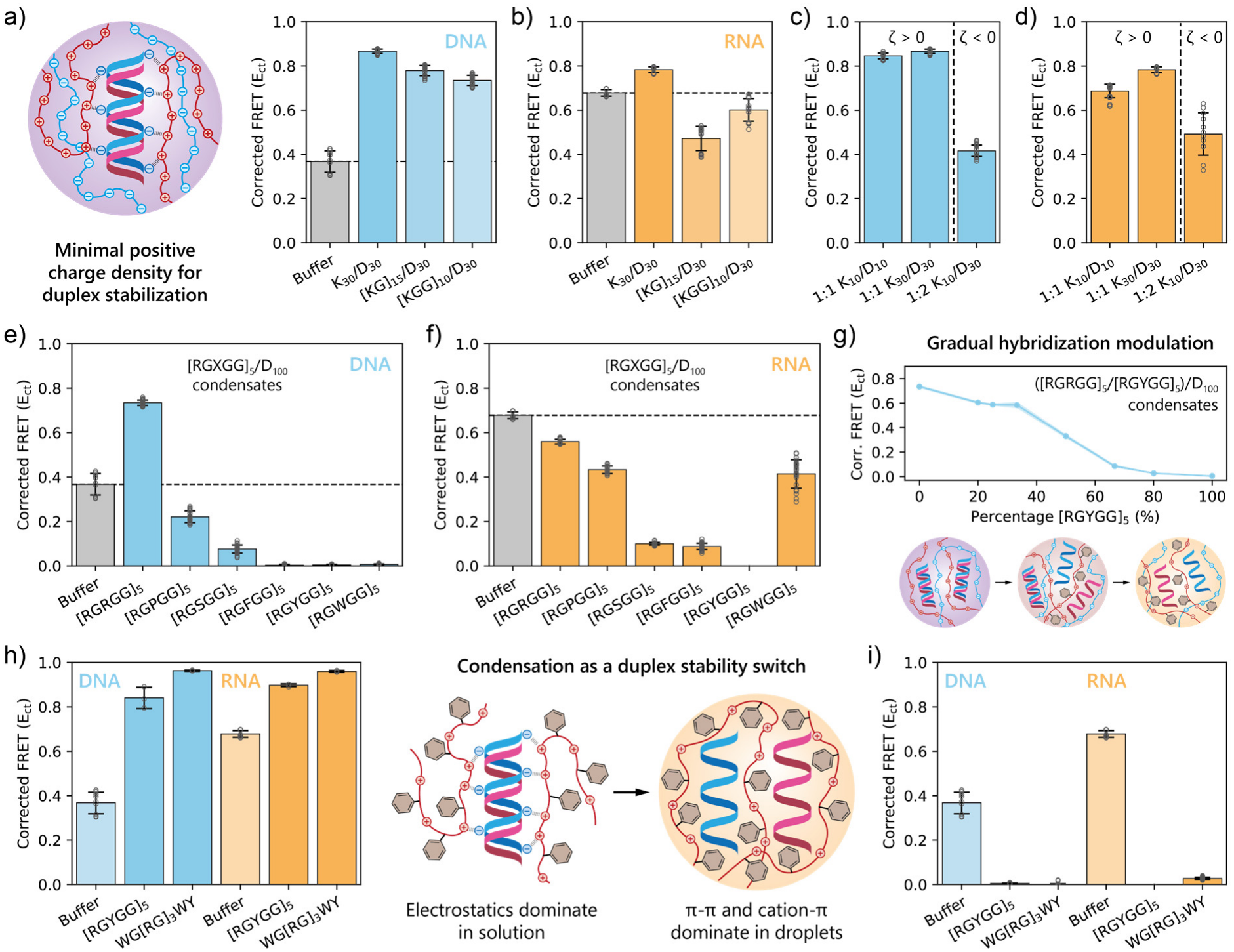
Three distinct effects of condensate molecular grammar on nucleic acid duplex stability. **a,b)** A minimal positive charge density is required for duplex stabilization in heterotypic condensates. Corrected FRET efficiency of **a)** DNA and **b)** RNA in heterotypic condensates with different lysine density. Dotted line is drawn as a guide to the eye at the buffer FRET efficiency. **c,d)** Comparison of FRET efficiency for **c)** DNA and **d)** RNA between heterotypic condensates with equal charge ratio (1:1 K_10_/D_10_ and 1:1 K_30_/D_30_ both at 10 mM, which were shown in ref.^37^ to have a positive ζ-potential) and condensates prepared with an excess of a longer negatively charged peptide (5 mM K_10_ : 10 mM D_30_, which were shown to have a negative ζ-potential). **e-f)** Modulation of nucleic acid stability inside condensates by amino acid substitutions. **e)** Amino acid substitutions in [RGXGG]_5_/D_100_ condensates stabilize dsDNA in case of X = R, but decrease DNA duplex stability for non-cationic residues and completely melt dsDNA in case of aromatic residues. Dotted line is drawn as a guide to the eye at the buffer FRET efficiency. **f)** All [RGXGG]_5_/D_100_ condensates destabilize dsRNA. **g)** Gradual modulation of DNA duplex stability in ([RGRGG]_5_/[RGYGG]_5_)/D_100_ condensates by changing the percentage of [RGYGG]_5_. **h,i)** Condensation as a duplex stability switch. **h)** In absence of condensates, aromatic, positively charged peptides stabilize duplexes compared to buffer conditions. **i)** Inside [RGYGG]_5_/D_100_ and WG[RG]_3_WY condensate droplets, the aromatic, positively charged peptides destabilize both DNA and RNA duplexes compared to buffer conditions, likely due to competing π-π and cation-π interactions with the nucleobases.

### Duplex stability can be gradually tuned through condensate compositional changes

The results on different condensates suggest that it may be possible to alter the stability of nucleic acid duplexes by introducing different amino acids in the sequence of the condensate-forming peptides. We therefore investigated heterotypic condensates prepared with D_100_ and the arginine-rich peptide [RGXGG]_5_, which is based on the RGG-repeat domain in many IDRs,^38^ which is often flanked by aromatic residues,^39^ and in which X can be an additional arginine, or a serine, proline, phenylalanine, tryptophan or tyrosine residue.

As expected from previous results, we found that [RGRGG]_5_/D_100_ condensates stabilize DNA duplexes, while mildly destabilizing RNA duplexes (Figure 4e,f). In contrast, all other [RGXGG]_5_/D_100_ condensates destabilized both DNA and RNA duplexes. The condensates made with [RGFGG]_5_, [RGYGG]_5_ and [RGWGG]_5_, which contain aromatic amino acids, all completely melted the dsDNA, similar to what we observed for heterotypic condensates with aromatic moieties in Figure 2, and except for [RGWGG]_5_, significantly destabilized dsRNA. [RGSGG]_5_/D_100_ and [RGPGG]_5_/D_100_ condensates, however, do not contain aromatic amino acids, but did show a moderate destabilization of the DNA and RNA duplexes.

We hypothesized that biomolecular condensates could leverage the observed stabilizing and destabilizing effects of charged and aromatic amino acids in the sequence, respectively, to regulate the hybridization state of nucleic acids through compositional control of amino acid sequence or multicomponent condensates. We tested this hypothesis by gradually changing the aromatic amino acid content in three-component condensates made of stabilizing [RGRGG]_5_, destabilizing [RGYGG]_5_ and D_100_ as a charge counterpart. We observed that as the ratio of [RGYGG]_5_/[RGRGG]_5_ increased, DNA FRET efficiency gradually decreased, indicating that the duplexes gradually dehybridized (Figure 4g). DNA duplex stability can thus be modulated by changing the aromatic amino acid content of condensates.

### Condensation as a duplex stability switch

For [RGYGG]_5_ and WG[RG]_3_WY, peptides that contain both aromatic and positively charged amino acids, we observed a clear destabilization of both DNA and RNA duplexes inside condensates (Figure 4i). However, when we looked at the effect of these peptides in dilute buffer conditions (Figure 4h), in absence of either the polyanion or high salt concentrations, we observed that they exhibited a strong stabilizing effect, similar to K_n_ and R_n_ peptides in dilute conditions (Supplementary Figure 23). This suggests that electrostatic effects with the nucleic acid backbone dominate in solution, and stabilize the duplexes under these conditions, while inside the condensates, the peptide density is high enough and positive charges are screened to such an extent that other effects, such as base stacking disruption through π-π interactions with aromatic amino acids, take over, resulting in surprising effects on nucleic acid duplex stability. In this way, condensation of peptide or protein sequences with aromatic and positively charged moieties may act as a duplex stability switch, which could give these proteins different functions in the condensed and dilute state.

### Optimized sequence grammar for specific biomolecular condensate functions

Our results on short peptide condensates indicate that condensate molecular grammar may be used to tune nucleic acid hybridization. Therefore, we hypothesize that condensates that mediate storage, processing or assembly of specific nucleic acids may contain optimized molecular grammar to support their specific functions. To test this hypothesis, we analyzed a set of intrinsically disordered proteins that form condensates with reported functions involving specific hybridization states of nucleic acids.^1^ We determined the intrinsically disordered regions using the DisProt database or IUPred and analysed their sequence composition in terms of the enrichment of specific amino acids and aromatic, positively/negatively charged or aliphatic residues with respect to the average amino acid abundance in the respective organism (Figure 5a,b; Supplementary Figure 24,25).

**Figure 5:**
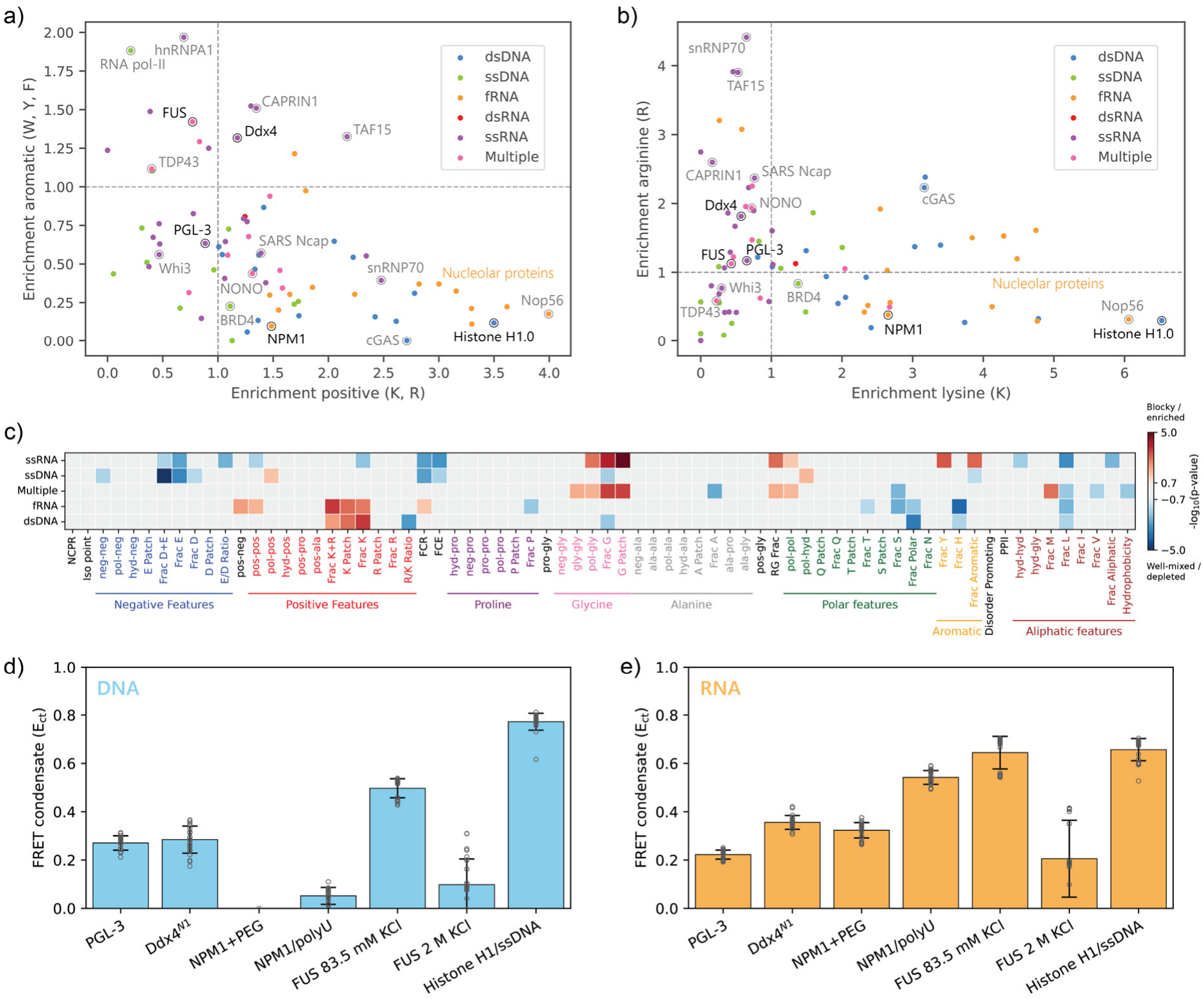
Biomolecular condensates have grammars that match their functions involving specific nucleic acid hybridization states. Folded RNA is abbreviated as fRNA. **a,b)** Bioinformatics analysis of condensate-forming proteins with functions involving specific hybridization states of nucleic acids: relative enrichment of **a)** positive and aromatic amino acids and **b)** lysine and arginine in IDR sequences with respect to their average abundance in the respective species. **c)** Compositional and patterning features enriched or depleted in the IDRs of human proteins that interact with different nucleic acid hybridization states compared to the human IDRome, according to NARDINI+ analysis.^9^ **d,e)** Corrected FRET efficiency of **d)** DNA and **e)** RNA inside in vitro reconstituted biomolecular condensates with different molecular grammars, labelled in black in a,b).

The figure shows that IDRs with an enrichment of aromatic residues correlate with functions involving single-stranded nucleic acids (Figure 5a), while IDRs rich in positively charged residues, and specifically lysines (Figure 5b), correlate with functions involving double-stranded DNA or folded RNA, as is the case for nucleolar proteins such as snoRNPs and histones. NARDINI+ analysis^9^ on our collection of proteins (Figure 5c) further shows depletion of charged residues in IDRs of proteins that interact with ssRNA or ssDNA compared to the average human IDRome and enrichment of aromatic residues in proteins that interact with ssRNA, while lysine is enriched in proteins that interact with dsDNA and folded RNA (fRNA). This matches our observations for peptide-based model condensates, and suggests that there is indeed a relationship between the sequence composition of proteins that form biomolecular condensates and their function.

To validate these predictions, we reconstituted five protein-based condensates situated at different points in the sequence space spectrum (labelled in black in Figure 5a,b; Supplementary Figure 24,25; see Supplementary Table 3 for GIN clusters): NPM1, the main component of the GC phase of the nucleolus, which is rich in negative charge and has a preference for interacting with single-stranded nucleic acids and G-quadruplexes;^40,41^ FUS, which is involved in, e.g., transcriptional regulation via recognition of ssDNA sequences,^42–44^ DNA damage response,^45–47^ mRNA splicing, stability, translation and transport,^48–50^ binds to ssDNA/RNA, dsDNA/RNA and G-quadruplexes^51,52^ and is rich in aromatic moieties and contains arginines that are essential for phase separation;^12^ histone H1, a linker histone that condenses chromatin and modulates transcription and DNA replication/repair,^53^ and is rich in lysines; PGL-3, which has a low fraction of both positive and aromatic residues, is largely aliphatic and is an essential component of P-granules, which regulate germline RNA metabolism and show enhanced phase separation with ssRNA;^54,55^ and Ddx4, a DEAD-box helicase and major constituent of germ granules,^56^ for which we purified the N1 IDR, which is rich in aromatic moieties, arginines and negative charge.

We indeed observe a low DNA and RNA FRET efficiency for PGL-3 condensates and for both homotypic NPM1+PEG condensates and heterotypic NPM1/pU condensates (Figure 5d,e; Supplementary Figure 26 for ΔFRET), indicating that they preferentially interact with single-stranded nucleic acids. Nevertheless, the destabilization in NPM1 condensates was significantly less pronounced for RNA. Similarly, for Ddx4 we observe low stability of both DNA and RNA duplexes, in line with previous FRET-based measurements by Nott *et al*. on Ddx4^14^ and NMR analysis by Rangadurai *et al*. on CAPRIN1,^13^ which is similar in composition to Ddx4. FUS forms condensates at low salt conditions (83.5 mM KCl), where cation-π interactions dominate, and at high salt concentrations (2 M KCl), where π-π interactions dominate.^57^ Under both conditions, the DNA and RNA FRET efficiency are lowered compared to buffer (Supplementary Figure 26) – in line with NMR measurements by Zheng and Fawzi showing G-quadruplex destabilization at low salt conditions^16^ – but this effect is significantly stronger in the high salt condition, where positive charges on arginines are neutralized by chloride ions and any stabilizing effect they might have is diminished. Lysine-rich histone H1/ssDNA condensates, however, significantly stabilize DNA duplexes and only mildly destabilize RNA duplexes, perfectly replicating our observations with the K_n_/D_n_ peptide-based model condensates.

This shows that analysis of average IDR sequence compositions can predict nucleic acid duplex stability inside condensates, even without taking into account specific sequence features or folded domains. It suggests that average protein IDR composition in terms of abundant amino acid residues is an important determinant of condensate function and corroborates previous observations that IDR grammars are conserved between species, even when there is limited sequence conservation.^9^

## Discussion

We have shown that many biomolecular condensate grammars destabilize duplexes, especially when they are rich in aromatic residues, consistent with the preferential interaction with single-stranded nucleic acids in our MD-simulations. Charge-rich condensates, however, can stabilize duplexes, but are more effective at stabilizing DNA than RNA duplexes. This agrees with work by Nakashima *et al*. and Wadsworth *et al*. and our own observations (Supplementary Figure 27) that at high nucleic acid concentrations, ssRNA is more prone to form condensates with short positively charged peptides or Mg^2+^ than ssDNA is.^58,59^ Their MD simulations and SAXS measurements showed that ssDNA adopted a more compact structure, while ssRNA has a more expanded and disordered structure that interacts more strongly with positively charged peptides, shifting the balance towards duplex destabilization for RNA. Combined with our MD-simulations, this provides a molecular rationale for why certain condensate grammars are destabilizing. For the stabilization effect by charge-rich condensates, our Van ’t Hoff analysis (Figure 2h) indicates an entropic origin. This may hint at more efficient charge screening of and counterion release from the high-charge-density duplex backbone in these condensates compared to buffer. In addition, whereas the aromatic- and arginine-rich CAPRIN1 condensates promoted dehybridization by decreasing the hybridization rate,^13^ lysine-rich condensates showed limited interactions with nucleic acids (Figure 3a) and may therefore allow for faster hybridization rates than other condensates, favouring hybridization.

The ability of most biomolecular condensates to destabilize nucleic acid duplexes, and specifically RNA-RNA interactions, could be an effective strategy to mitigate RNA aggregation, which is prone to occur under cellular salt conditions,^60,61^ especially in the concentrated condensate environment.^61^ In stress granules, RNA-RNA interactions were shown to be essential for condensate integrity,^62^ but helicases such as DDX3X are required to weaken RNA-RNA interactions and keep the granules in a functional, liquid state.^63,64^ A condensate environment that intrinsically weakens RNA-RNA interactions could therefore be beneficial to maintain the dynamic properties and function of condensates. Weakening of RNA-RNA interactions may also be essential to keep RNA genomes functional, both in viruses and potentially in early evolutionary stages of life.^65^ Roden *et al.* showed that SARS-Cov-2 nucleocapsid protein, which is rich in polar uncharged amino acids, reduced extensive trans contacts between RNA strands to avoid irreversible entanglement of complementary RNAs.^65^

While most condensates may be tuned to weaken nucleic acid interactions, there are several cases where high duplex stability is essential for function. Lysine-rich heterochromatin condensates keep chromatin in a stable and transcriptionally repressed double-stranded state, while charge-neutralization through lysine acetylation activates the DNA for transcription.^66,67^ Superenhancer condensates formed by lysine-poor proteins such as BRD4 and MED1 can then further destabilize the DNA duplex to promote transcription (Figure 5a,b).^66,68^ Most of the other lysine-rich proteins we identified in Figure 5b are associated with the nucleolus, in which ribosomal RNA is produced and folded, and where the inner FC phase is essentially a complex coacervate of lysine-rich and glutamate-rich sequences, while the DFC and GC phases additionally contain arginine-rich proteins.^69^ This composition may serve to facilitate RNA folding, while arginine-rich snoRNPs prevent misfolding by slightly weakening base-pairing to allow for structural reorganization in the process of pre-ribosome assembly,^70^ consistent with proximity labelling experiments showing that rRNA structure is mildly destabilized in the GC.^23^ In this way, the nucleolar sub-phases may set up a gradient in duplex stability, analogous to their gradient in pH.^69^

In the current study, we investigated hybridization of complementary RNA and DNA strands. While we see a similar effect for all nucleic acid lengths and sequences tested, interactions with specific folded RNAs may differ. In Ddx4 condensates, duplexes are destabilized, while folded RNAs were stabilized.^14^ A G-quadruplex was destabilized when it was used to form condensates with polylysine, while an i-motif was stabilized,^21^ and the arginine-rich snoRNP Nop-1 disrupted ribozyme folding, but not P1 hairpin folding.^70^ Although the absolute stabilities of these nucleic acid structures may differ, relative trends in the effect of condensate grammar may still hold. For example, MD-simulations showed that lysine-rich condensates were less destabilizing for an RNA-hairpin than arginine-rich condensates.^19^ Studying the effect of different condensate grammars on specific folded RNAs is therefore an interesting route for future research.

Lastly, our study provides fundamental insights into how the local environment inside condensate-based synthetic cells or protocells at the origins of life may aid the storage and replication of genetic information.^71,72^ The differential effect of condensates on DNA and RNA duplex stability may further help explain how RNA and DNA evolved for different functions in primitive cells.

## Conclusion

Using a FRET-based nucleic acid hybridization sensor in model peptide-based condensates, we uncovered how condensate molecular grammar impacts nucleic acid hybridization. While most condensate compositions destabilize nucleic acid duplexes, lysine-rich condensates with a minimal positive charge density were surprisingly effective at stabilizing duplexes. Our atomistic MD simulations revealed that these differential effects arise from condensate-composition-dependent preferences for interactions with single-stranded or duplexed nucleic acids. Varying the fraction of positively charged to aromatic residues in condensates allowed for gradual tuning of nucleic acid stability, while peptides enriched in both aromatic and positively charged residues stabilized duplexes in solution but destabilized them within condensates, allowing condensation to act as a duplex stability switch. Bioinformatics analysis, complemented by FRET measurements in reconstituted protein condensates, further showed that our observations of the effect of condensate composition on duplex stability correlate with cellular functions involving specific nucleic acid hybridization states, indicating that cells may have optimized biomolecular condensate compositions to tune nucleic acid hybridization towards specific functions. In addition to giving insight into regulation of nucleic acid hybridization in biological systems, our observations may aid the development of nucleic acid self-replication or ribozyme function in condensate-based synthetic cells and the study of the origins of life.^71,72^

## Author contributions

I.B.A.S. conceived the idea. I.B.A.S., A.N.L.V., M.H.I.v.H. and E.S. designed the experiments. I.B.A.S., A.N.L.V., M.H.I.v.H., M.J.F.v.d.H. and A.J.E.G. performed FRET experiments. I.B.A.S. performed FRET-based melting temperature measurements and bioinformatics analysis and purified FUS and PGL-3. A.N.L.V. performed CSC measurements. M.H.I.v.H. performed UV-Vis melting temperature measurements. M.B. and A.B. performed and analyzed molecular dynamics simulations. F.Z.M., S.D., M.C. and C.B. performed and analyzed DSC measurements. I.B.A.S., M.H.I.v.H. and E.S. wrote original draft. I.B.A.S., A.N.L.V., M.H.I.v.H., M.B., A.B., C.B. and E.S. reviewed and edited the paper. E.S., C.B. and A.B. acquired funding. E.S., C.B. and A.B. supervised the project. All authors have read and agreed to the final version of the paper.

## Supporting information

Supplementary Inforamtion

## Acknowledgements

The authors would like to thank Jelle Postma for help with setting up the FRET-microscopy method at Radboud University, Vinca Yadav and Sebastian Eguiguren from the light microscopy facility for help with setting up the FRET method at MPI-CBG, Alain André for expression and purification of NPM1, Zohaib Hussain for expression and purification of Ddx4^N^^1^, Tadhg Bonnington for synthesizing [GRGLW]_3_ and [GRGLY]_3_, Barbara Borgonovo from the protein biochemistry facility at MPI-CBG for advice and help with FUS purification, Diego Shetreet for assisting in PGL-3 purification, Karina Nakashima for feedback on the manuscript, and the Spruijt, Hyman and Jülicher lab for fruitful discussions.

## Methods

### Materials

All chemicals and peptides were used as received from commercial suppliers unless stated otherwise, as detailed in Supplementary Information Section 1.1. The DNA and RNA oligos used in the study are listed in Supplementary Table 1. Nucleophosmin-1 (NPM1) was expressed and purified previously, as described in ref.^73^. FUS-SNAP, PGL-3 and Ddx4^N^^1^ were expressed and purified as described in Supplementary Information Section 1.2.

### Melting curves by UV-Vis spectroscopy

To determine the melting temperature (T_m_) of dsDNA and dsRNA, absorbance at 260 nm as a function of temperature was measured using a JASCO UV-Vis spectrophotometer equipped with a Peltier-controlled cell holder. A 1 mL sample containing 0.5 μM oligonucleotides in 10 mM Tris pH 8.0 with 15 mM NaCl and 0.5 mM MgCl_2_ was prepared in a microcentrifuge tube, heated at 95 °C for 2 minutes and transferred to a quartz cuvette and sealed. The cuvette was incubated at 70 °C in the spectrophotometer for 30 minutes and a measurement was performed, in which the temperature was lowered in steps of 1 °C per minute, and holding the sample at intervals of 1 °C for 30 seconds. A blank with 10 mM Tris pH 8.0 with 15 mM NaCl and 0.5 mM MgCl_2_ was used before each measurement. The 260 nm signal was normalized by setting the maximum A260 at 1.0 and minimum at 0.0 and fitted to Equation 1 where *c* represents the inflection point and was taken as the T_m_.

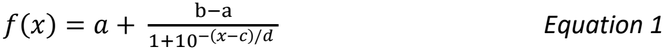

### FRET sample preparation

Generally, for FRET measurements, samples containing 0.1 μM of both the Cy3- and Cy5-oligo, 10 mM Tris pH 8.0, 15 mM NaCl, 0.5 mM MgCl_2_ and the peptides of interest were made at a total sample volume of 50 μL. Peptide and protein concentrations used are detailed in Supplementary Information Section 1.3. For FRET measurements in buffer, in absence of condensates, 0.4 µM of both the Cy3- and Cy5-oligo was used to be in the measurable range for the confocal microscope detector. Samples were prepared by mixing nuclease-free water, Tris buffer, NaCl, MgCl_2_ and the oligos, after which they were vortexed and centrifuged briefly, heated to 95 °C for two minutes and left to cool down to room temperature for at least half an hour. Peptides or proteins were added and samples were vortexed briefly after addition of each peptide/protein, before being transferred to a microscopy slide, cuvette or 96-well plate.

### Confocal FRET measurements

Generally, FRET samples were imaged in PLL-*g*-PEG (SuSoS AG) modified 18-well chambered μ-slides with glass bottom (Ibidi GmbH, Germany). Samples were incubated in the well slide for 5 minutes before image acquisition. FRET efficiencies of dsRNA or dsDNA with a Cy3/Cy5 FRET pair were determined inside condensates using a Leica Sp8x laser scanning confocal microscope equipped with a white-light laser, HyD detectors and a 100× magnification oil-immersion objective and the whole setup was incubated at 29 – 30 °C, images were saved in 16-bit 256x256 pixels format. FRET efficiencies in absence of condensates were determined using a 10× magnification objective and images were saved in 16-bit 16x16 pixels format. Three fluorescence channels were recorded for each image: Cy3 donor emission at 555 – 620 nm after Cy3 donor excitation at 514 nm (DD_obs_), Cy5 acceptor emission at 650 – 750 nm after Cy3 donor excitation at 514 nm (DA_obs_) and Cy5 acceptor emission at 650 – 750 nm after Cy5 acceptor excitation at 633 nm (AA_obs_). ImageJ was used to quantify the fluorescence intensities from the obtained images. Circular regions of interest (ROIs) were selected inside three different droplets per image, and for each ROI the average DD, DA and AA signal was quantified. The corrected FRET intensity was then calculated according to Equation 2:

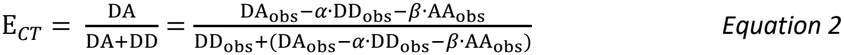

Where the correction terms *α* = DA_donor_/DD_donor_ and *β* = DA_accept_/AA_accept_ are determined for samples containing only donor or only acceptor, respectively, and a non-labelled complementary strand. ΔFRET values were calculated by subtracting the corrected FRET efficiency of the respective buffer condition from the corrected FRET efficiency measured inside the condensates. Detailed imaging settings and analysis of FRET data can be found in Supplementary Information Section 1.4.

### Melting curves and Van ’t Hoff analysis inside condensates by FRET-microscopy

Samples were prepared as described above and immediately loaded into a temperature-controlled flowcell as described in ref.^74^, sealed with two-component silicone glue Twinsil (Picodent), and allowed to equilibrate at 20 °C for 5-10 minutes before the first measurement. Flowcells were constructed with a 22 × 22 × 0.17 mm^3^ PEGylated coverslip and a 75 × 25 × 1 mm^3^ sapphire slide as bottom and top surfaces, respectively, using parafilm strips as spacers. Proportional-integral-derivative (PID)-controlled Peltier elements affixed to the sapphire slide enabled regulation of flowcell temperature, as previously described.^75^ The sapphire, coverslip and spacers were adhered by heating the assembled flowcell to 50 °C for 2 min, then returning to 20 °C. FRET efficiencies of dsDNA or dsRNA inside condensates at different temperatures were determined using a Zeiss LSM 780 NLO 2-photon inverted microscope equipped with an argon multiline 458, 488 and 514 nm laser, a HeNe 633 nm laser, MBS Twingate 458/514 and 488/561/633 scan heads and confocal PMTs, with a Zeiss Plan Apo 63x (1.4 NA) oil-immersion objective for the samples with condensates and a Zeiss Plan Apo 10× (0.45 NA) Air objective for the samples without condensates. FRET efficiencies were recorded and calculated as described above. To probe the FRET efficiency at a range of temperatures, the sample was initially equilibrated at 20 °C, then left to equilibrate for 5 minutes at the lowest measurement temperature after which images were acquired. Subsequently, the temperature was increased in a step-wise fashion, while giving the sample 5 minutes equilibration time at each step before acquiring images. Finally, the sample was equilibrated at 20 °C again to test recovery of the FRET signal. Condensates were not observed to grow or shrink significantly at any of the probed temperatures.

Duplex melting temperatures were obtained by fitting the change in FRET efficiency to sigmoidal Equation 3, where *s* is the slope of the melting transition:

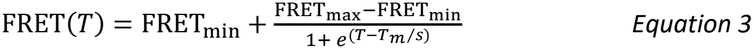

For the Van ’t Hoff analysis, the FRET melting curves were normalized, assuming full hybridization at the maximum FRET signal (lowest temperature) and full dehybridization at the lowest FRET signal (highest temperature). The equilibrium constant *K* for the duplex dissociation reaction ds ⇌ ssCy3 + ssCy5 was calculated according to Equation 4, assuming equal concentrations of the Cy3- and Cy5-ssDNA:

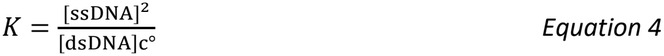

where *c*° is the standard concentration of 1 M. The enthalpic and entropic contribution to duplex dissociation were then calculated by creating a Van ‘t Hoff plot (*lnK* vs. 1/*T*) and calculating Δ*H*° and Δ*S*° from the slope and intercept of the linear regression:

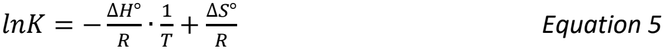

More detailed imaging settings and description of melting temperature and Van ’t Hoff analysis can be found in Supplementary Information Section 1.5.

### Duplex formation dynamics inside condensates

Samples were prepared that initially only contained the Cy5-labelled strand at sample concentrations of 0.2 µM Cy5 10-mer DNA, 10 mM Tris pH 8.0, 15 mM NaCl, 0.5 mM MgCl_2_, 10 mM K_30_ and 10 mM D_30_ in nuclease-free water. Samples were prepared by mixing nuclease-free water, Tris buffer, NaCl, MgCl_2_ and Cy5-oligo, after which they were vortexed and centrifuged briefly, heated to 95 °C for two minutes and left to cool down to room temperature for at least half an hour. D_30_ and K_30_ were added and samples were vortexed briefly after addition of each peptide (t = −7 min), before being transferred to a PLL-*g-*PEG modified 6-channel glass bottom µ-Slide VI^0.5^ (Ibidi GmbH, Germany). Samples were incubated in the slides for 5 min, after which the reference image was taken (t = −120 s). The Cy3-labelled complementary DNA oligo (0.2 uM) was added carefully to the channel, after which the sample was imaged every 30 s for 15 minutes (t = 20 – 920 s). FRET efficiencies inside the condensates were determined as described above, but with image recording at a line scanning speed of 200 Hz and higher laser power. The fluorescence intensities were corrected for photobleaching using a control sample containing pre-hybridized Cy3- and Cy5-labelled DNA. Any change in fluorescence in this sample was assumed to be caused by photobleaching. A linear fit was determined from the change in fluorescence intensities of this control sample and used to offset the measured intensities of the sample that initially contained only Cy5-labelled DNA. The corrected intensities were subsequently used to determine the FRET values, applying the blead-through correction (α and β correction terms) described above.

### All-Atom Molecular Dynamics Simulations

All MD simulations were performed using GROMACS 2022.7.^76^ Initial dsRNA (ACCUUGUUCC/GGAACAAGGU) and dsDNA (ACCTTGTTCC/GGAACAAGGT) structures were generated using AlphaFold3,^77^ while the corresponding ssRNA and ssDNA sequences were ACCUUGUUCC and ACCTTGTTCC, respectively. Nucleic acid duplexes were modelled using the DES-Amber force field developed by Shaw and co-workers.^78^ Each system was simulated in a rhombic dodecahedral box (∼150 nm³).

Condensate environments were modelled using 10 K_5_ and 10 D_5_ peptides (K_5_/D_5_), 10 R_5_ and 10 D_5_ peptides (R_5_/D_5_), or five WG[RG]_3_WY peptides. Peptide structures were generated using LEaP (AmberTools18).^79^ Systems were subsequently solvated and neutralized with NaCl to a final concentration of 0.1 M.

Simulations included 100 ps of NVT equilibration (300 K), followed by 100 ps of NPT equilibration (300 K, 1 bar), using the v-rescale^80^ and Parrinello–Rahman^81^ algorithms for temperature and pressure coupling, respectively. Periodic boundary conditions were applied, with electrostatic interactions treated using particle mesh Ewald (1 nm real-space cutoff)^82^ and van der Waals interactions using a 1 nm cutoff. Bond lengths were constrained using LINCS,^83^ allowing a 2 fs integration time step. Production simulations were run for 1 μs per system in each condensate environment. All systems were simulated in triplicate, yielding a total aggregate simulation time of 36 μs (4 nucleic acid systems × 3 environments × 3 independent replicas × 1 μs). A detailed description of the molecular dynamics simulations can be found in Supplementary Information Section 1.7.1.

### Molecular Dynamics Analysis

All trajectory analyses were performed using GROMACS 2022.^76^ Contacts between peptide and nucleic acid residues were quantified with gmx pairdist (cutoff 0.4 nm, heavy atoms only), normalized per nucleotide, and averaged over the final 500 ns of three independent replicas (SEM reported). Hydrogen bonds were identified with gmx hbond (default geometric criteria), resolved by functional group (phosphate, sugar, base). Stacking interactions between nucleobases and aromatic residues (arginine guanidinium, tryptophan indole, tyrosine phenol) were evaluated for the R_5_/D_5_ and WG[RG]_3_WY systems using MDAnalysis,^84^ based on three simultaneous geometric criteria:^85,86^ centroid–centroid distance < 0.6 nm, plane–plane angle < 35°, and inter-centroid vector–base plane angle between 20° and 160°. Contact lifetimes were defined using a hysteresis-based criterion (contact onset at 0.38 nm, release at 0.50 nm) following ref.^87^; durations from all replicas were pooled to maximize tail statistics. A detailed description of the molecular dynamics analysis can be found in Supplementary Information Section 1.7.2.

### Bulk FRET measurements by plate reader assay for peptides in bulk conditions

Bulk FRET measurements in absence of condensates, but with K_n_, R_n_, D_n_, [RGYGG]_5_ and WG[RG]_3_WY peptides were performed by a plate reader assay. Samples were prepared in triplo as detailed above and transferred to a 96-well plate with black walls and transparent bottom. The FRET efficiency at 29 °C was measured on a Tecan Spark M10 plate reader equipped with a xenon-flash lamp and double monochromators. Samples were shaken for 10 seconds after which the DD, DA and AA fluorescence intensity were recorded. For the DD measurement, the donor fluorophore Cy3 was excited at 514 nm (bandwidth 20.0 nm) and the donor (DD) emission signal was recorded at 568 nm (bandwidth 20.0 nm). For the DA measurement, the donor fluorophore Cy3 was excited at 517 nm (bandwidth 20.0 nm) and the Cy5 acceptor (DA) emission signal was recorded at 678 nm (bandwidth 20.0 nm). For the AA measurement, the acceptor fluorophore Cy5 was excited at 633 nm (bandwidth 20.0 nm) and the acceptor (AA) emission signal was recorded at 678 nm (bandwidth 20.0 nm). FRET efficiency was calculated according to Equation 2, and corrected with the *α* and *β* determined from plate reader FRET measurements for samples with only donor or only acceptor.

### Bioinformatics analysis of condensate-forming proteins

A collection of condensate-forming proteins with known functions involving single- or double-stranded DNA or RNA or folded RNA was assembled based on literature.^1,2,7,12,54,69,88–124^ Protein sequences were taken from the primary literature or from the UniProt database.^125^ If the protein was present in the DisProt database,^126^ intrinsically disordered regions (IDRs) were taken from there; if not, IDRs were predicted using IUPred3.^127^ Proteins were categorized based on whether the literature-reported condensate function involved: i) ssDNA, ii) dsDNA, iii) ssRNA, iv) dsRNA or v) folded (f)RNA, and annotated for the organismal species and type of biomolecular condensate they are found in. A Python analysis pipeline was written to analyze the sequence composition of the proteins in terms of the fraction of individual amino acids and in terms of the fraction of positive (R, K), negative (D, E), aliphatic (G, A, V, L, I, P) and aromatic (W, Y, F) amino acids in the sequence. Relative enrichment of specific amino acids in IDR sequences with respect to their average abundance in the respective species were calculated using literature-reported average amino acid abundances of different species: Homo sapiens,^128^ Xenopus laevis,^128^ SARS-CoV,^128^ Saccharomyces cerevisiae,^129^ Drosophila melanogaster,^128^ Escherichia coli,^130^ Schizosaccharomyces pombe,^131^ Caenorhabditis elegans,^132^ Arabidopsis thaliana^133^ and Rotavirus A^134^.

NARDINI+ analysis was performed on all human proteins in the collection, or human homologs when they existed, which were categorized according to their nucleic acid interaction. NARDINI+ analysis was performed using the ‘NARDINI+_from_accession.ipynb’ Google Colab notebook from https://github.com/kierstenruff/RUFF_KING_Grammars_of_IDRs_using_NARDINI-. To compare the sequences to the rest of the human IDRome, the min/max log10 was set to 10, and the minimum z-score was set to 0.7, following the paper by Ruff et al.^9^

