## Supplementary Inforamtion for "Molecular grammar tunes nucleic acid hybridization in biomolecular condensates"

[b] Current addresses: Max Planck Institute of Molecular Cell Biology and Genetics, Pfotenhauerstraße 108, 01307 Dresden, Germany / Max Planck Institute for the Physics of Complex Systems, Nöthnitzer Straße 38, 01187 Dresden, Germany.

[e] Current address: Institute of Physics, École Polytechnique Fédérale de Lausanne, 1015 Lausanne, Switzerland.

Correspondence: evan.spruijt@ru.nl, smokers@mpi-cbg.de

### Table of Contents



**1. Materials and methods ... 3**

- *1.1. Materials ... 3*
- *1.2. Protein purification ... 4*
  - 1.2.1. FUS-SNAP purification ... 4
  - 1.2.2. PGL-3 purification ... 4
  - 1.2.3. $Ddx4^{N1}$ purification ... 4
- *1.3. Sample preparation for FRET measurements ... 5*
  - 1.3.1. Preparation of oligo stocks ... 5
  - 1.3.2. Condensate sample compositions and buffer controls ... 5
  - 1.3.3. Control samples: mismatched strands, alternative FRET pairs, other nucleic acid lengths ... 6
- *1.4. FRET measurement by confocal microscopy ... 7*
  - 1.4.1. General FRET confocal procedure ... 7
  - 1.4.2. Control experiments 10-mer RNA at 38 °C ... 8
- *1.5. Measurement of melting temperatures inside condensates ... 8*
- *1.6. Differential scanning calorimetry ... 10*
- *1.7. Molecular dynamics simulations ... 10*
  - 1.7.1. All-Atom Molecular Dynamics Simulations ... 10
  - 1.7.2. Molecular Dynamics Analysis: ... 11
- *1.8. Critical salt concentration measurements ... 12*

**2. Supplementary data ... 13**

**3. Supplementary references ... 24**

### 1. Materials and methods

#### 1.1. Materials

All chemicals and reagents were used as received from commercial suppliers unless stated otherwise. We used Ambion nuclease-free water (not DEPC treated, autoclaved, 0.2 um filtered) from Invitrogen for samples containing nucleic acids. For other samples we used Milli-Q water (i.e., ultrapure deionized water, 18.2 MΩ cm) from Millipore Corporation.

The following compounds were purchased from Sigma Aldrich: sodium chloride, potassium chloride, HEPES, ethylenediaminetetraacetic acid, poly(diallyldimethylammonium chloride) (PDDA, 200 – 350 kDa, 20 wt.% solution in $H_2O$), magnesium chloride hexahydrate, polyuridylic acid potassium salt (polyU), poly(ethylene glycol) (MW = 8,500 – 11,500 g/mol), sodium triphosphate pentabasic, adenosine triphosphate disodium salt hydrate, histone H1 protein (bovine).

Tris-(hydroxymethyl)-aminomethane (Tris), volumetric 1.0 M hydrochloric acid, volumetric 1.0 M sodium hydroxide, sodium perchlorate, 1,3,5-benzenetricarboxylic acid (trimesic acid), Invitrogen nuclease-free Tris 1M pH 8.0, Invitrogen nuclease-free Tris-EDTA buffer and Gibco 1 M HEPES pH 7.4 were purchased from Fisher Scientific. Citric acid was purchased from Fluorochem.

Poly-L-lysine hydrobromide (x = 10, 30, 100), poly-L-lysine hydrochloride (x = 10), poly-L-arginine hydrochloride (x = 10, 30), poly-L-ornithine hydrobromide (x = 30, 100) and poly-L-aspartic acid sodium salt (x = 10, 30, 100) were purchased from Alamanda polymers. $\text{L-histidine}_{20}$ TFA salt was purchased from Caslo ApS. Peptides $[RGRGG]_5$, $[RGSGG]_5$, $[RGPGG]_5$, $[RGFGG]_5$, $[RGWGG]_5$, $[RGYGG]_5$, $WG[RG]_3WY$, $[KG]_{15}$, $[KGG]_{10}$ and $[KGGG]_7KG$ were purchased as lyophilized TFA salts from Genscript Biotech. $[GRGLW]_3$ and $[GRGLY]_3$ were synthesized in house by solid-phase peptide synthesis.

DNA and RNA oligos (Supplementary Table 1) were purchased from Integrated DNA Technologies (IDT). PLL-*g*-PEG was purchased from SuSoS.

**Supplementary Table 1:** Oligonucleotide sequences used to study FRET efficiency in condensates. Ribonucleotides are represented as rA, rU, rG, rC. Only labelled sequences are shown, sequences without label were used in various control experiments.

| Name | Sequence (5'-3') | FRET donor/acceptor |
| --- | --- | --- |
| Cy3-DNA 10-mer | ACCTTGTTCC-Cy3 | Donor (Cy3/Cy5) |
| Cy5-DNA 10-mer | Cy5-GGAACAAGGT | Acceptor (Cy3/Cy5) |
| Cy3-RNA 10-mer | rArCrCrUrUrGrUrUrCrC-Cy3 | Donor (Cy3/Cy5) |
| Cy5-RNA 10-mer | Cy5-rGrGrArArCrArArGrGrU | Acceptor (Cy3/Cy5) |
| Cy3-$[ACTG]_2$ DNA 8-mer | Cy3-ACTGACTG | Donor (Cy3/Cy5) |
| Cy5-$[ACTG]_2$ DNA 8-mer | CAGTCAGT-Cy5 | Acceptor (Cy3/Cy5) |
| Cy3-$[ACTG]_3$ DNA 12-mer | Cy3-ACTGACTGACTG | Donor (Cy3/Cy5) |
| Cy5-$[ACTG]_3$ DNA 12-mer | CAGTCAGTCAGT-Cy5 | Acceptor (Cy3/Cy5) |
| Cy3-$[ACUG]_3$ RNA 12-mer | Cy3-rArCrUrGrArCrUrGrArCrUrG | Donor (Cy3/Cy5) |
| Cy5-$[ACUG]_3$ RNA 12-mer | rCrArGrUrCrArGrUrCrArGrU-Cy5 | Acceptor (Cy3/Cy5) |
| BHQ2-DNA 10-mer | BHQ2-GGAACAAGGT | Acceptor (Cy3/BHQ2) |
| BHQ2-RNA 10-mer | BHQ2-rGrGrArArCrArArGrGrU | Acceptor (Cy3/BHQ2) |
| AF488-DNA 10-mer | ACCTTGTTCC-AF488 | Donor (AF488/AF594) |
| AF594-DNA 10-mer | AF594-GGAACAAGGT | Acceptor (AF488/AF594) |

#### 1.2. Protein purification

##### 1.2.1. FUS-SNAP purification

FUS-SNAP was purified as a 6×His-MBP-3C-FUS-SNAP construct from 2 L SF9 insect cells using the FlexiBAC system.[1] Cells were harvested by centrifugation for 10 min at 300× g after 72h viral infection, resuspended in 100 ml lysis buffer (50 mM HEPES pH 7.4, 500 mM KCl, 5% glycerol, 1 mM DTT, protease inhibitor cocktail (Roche cOmplete, EDTA free), benzonase, 2 mM $MgCl_2$) and lysed by two passages through an LM20 microfluidizer (IDEX MPT) at 10000 psi. The lysate was centrifuged at 13000 rpm for 1 hr at 15 °C in a JA-25.50 rotor (Beckman-Coulter). All steps from this point were carried out at room temperature. The supernatant was filtered through a 0.2 µm filter and loaded onto two 5 mL MBPTrap HP columns (Cytiva), rinsed with wash buffer (50 mM HEPES pH 7.4, 500 mM KCl, 5% glycerol, 1 mM DTT) and eluted with elution buffer (50 mM HEPES pH 7.4, 500 mM KCl, 5% glycerol, 1 mM DTT, 10 mM maltose). The protein fraction was incubated with 6×His-3C protease (1:100 ratio) overnight, concentrated and purified further using size-exclusion chromatography using a HiLoad 16/60 Superdex 200 column (Pharmacia Biotech) in storage buffer (50 mM HEPES pH 7.4, 500 mM KCl, 5% glycerol, 1 mM DTT). The purified protein was concentrated to 30.6 µM, aliquoted, flash-frozen in liquid nitrogen and stored at -80 °C.

##### 1.2.2. PGL-3 purification

Untagged PGL-3 was purified as a PGL-3-TEV-His6-mEGFP construct from 1 L SF9 insect cells using the FlexiBAC system,[1] following the protocol from Jawerth *et al.* and Saha *et al.*[2,3] Cells were harvested by centrifugation for 10 min at 500× g after 72h viral infection, resuspended in 100 mL lysis buffer (25 mM HEPES pH 7.25, 300 mM KCl, 10 mM imidazole, 1 mM DTT, protease inhibitor cocktail (Roche cOmplete, EDTA free), benzonase, 5 mM $MgCl_2$) and lysed by two passages through an LM20 microfluidizer (IDEX MPT) at 15000 psi. The lysate was centrifuged at 12500 rpm for 45 minutes at 15 °C in a JA-25.50 rotor (Beckman-Coulter). All steps from this point were carried out at room temperature. The supernatant was filtered through a 0.2 µm filter cup and loaded onto two 5 mL Protino Ni-NTA columns (Macherey-Nagel), rinsed with wash buffer (25 mM HEPES pH 7.25, 300 mM KCl, 20 mM imidazole, 1 mM DTT) and eluted with elution buffer (25 mM HEPES pH 7.25, 300 mM KCl, 250 mM imidazole, 1 mM DTT). The protein was purified further using anion exchange chromatography. The protein sample was diluted 6× in buffer without KCl to reach a 50 mM KCl concentration and loaded onto a 5 mL HiTrapQ HP anion-exchange column (Cytiva). Next, the column was subjected to a linear salt gradient from 50-550 mM KCl in buffer. The fractions containing the PGL-3 construct were pooled and incubated overnight with 6×His-tagged TEV protease (1:75 ratio) at 4 °C to cleave off the 6×His-mEGFP tag. The 6×His-mEGFP and TEV protease were removed on a 5 mL Protino Ni-NTA column (Macherey-Nagel) and flow-through containing untagged PGL-3 was collected. Untagged PGL-3 was further purified using size-exclusion chromatography using a HiLoad 16/60 Superdex 200 column (Pharmacia Biotech) in storage buffer (25 mM HEPES pH 7.25, 300 mM KCl, 1 mM DTT). The purified protein was concentrated to 39.1 µM, aliquoted, flash-frozen in liquid nitrogen and stored at -80 °C.

##### 1.2.3. $Ddx4^{N1}$ purification

The HisTag-GST-TEV-DDX4 construct was expressed in E. coli BL21 cells. Transformed cells were pre-cultured overnight in 2× YT medium supplemented with 100 µg/mL kanamycin and then cultured at 37°C until OD600 reached 0.4–0.6. Protein expression was induced by adding 1 mM IPTG and allowed to proceed for 18 hours at 22°C. Subsequently, cells were pelleted and resuspended in lysis buffer (50 mM Tris-HCl (pH 7.5 at RT), 250 mM NaCl, 7 mM β-mercaptoethanol, 20 mM imidazole) and 1 mM phenylmethylsulfonyl fluoride, DNase I, and RNase to a concentration of 1 mg/10 mL. Cells were sonicated, and the supernatant was loaded onto a polystyrene column filled with HisPur Ni-NTA Resin and washed with lysis buffer. Elution was done using elution buffer (50 mM Tris-HCl (pH 7.5 at RT), 250 mM NaCl, 7 mM β-mercaptoethanol, 250 mM imidazole). PD-10 columns were then used to desalt and exchange the buffer of the eluted fractions with 25 mM Tris-HCl (pH 7.5 at RT), 250 mM NaCl, 7 mM β-mercaptoethanol. The buffer-exchanged fractions were concentrated using a centrifugal filter. Following this, the His-GST tag was cleaved by His-TEV protease (purified in-house), with a protein-to-protease concentration ratio of 10:1. The cleaved His-GST tag and TEV protease were removed through the second round of Ni-NTA column chromatography. The flow-through fractions were concentrated again using a centrifugal filter and dialyzed against Milli-Q water. The dialyzed protein solution was incubated in a heat block at 50 °C for 30 min, then centrifuged at 15,000 RPM for 1 hour at 4°C. The supernatant was isolated, its protein concentration measured using nanodrop and used to make condensates.

#### 1.3. Sample preparation for FRET measurements

##### 1.3.1. Preparation of oligo stocks

DNA and RNA oligo stock solutions were prepared by dissolving the oligos in TE buffer (10 mM Tris pH 8.0, 1 mM EDTA; home-made or Invitrogen) up to final concentrations of 0.1 mM for the Cy3- and Cy5-labelled oligos and of 1 mM for the unlabelled oligos. Upon addition of TE buffer the samples were vortexed, left for 15 minutes and vortexed again, after which they were aliquoted and stored at -20 °C (DNA) or 80 °C (RNA) until used. For RNA, a fresh stock was used for every day of experiments.

##### 1.3.2. Condensate sample compositions and buffer controls

For the different model condensate and biomolecular condensate samples, the following peptide/protein concentrations were used (Supplementary Table 2). Generally, samples were prepared in the standard 10 mM Tris pH 8.0, 15 mM NaCl, 0.5 mM $MgCl_2$ buffer unless other conditions were required for phase separation.

**Supplementary Table 2:** Condensate sample compositions.

| Condensate | Peptide/protein/polymer concentrations | Buffer | Oligo concentration |
| --- | --- | --- | --- |
| $K_n/D_n$, $R_n/D_n$ and $O_n/D_n$ (n = 10, 30, 100) | 10 mM (monomer-based) of each peptide | 10 mM Tris pH 8.0, 15 mM NaCl, 0.5 mM $MgCl_2$ | 0.1 µM |
| $WG[RG]_3WY$ homotypic | 5 mM $WG[RG]_3WY$ (molecule-based) | 10 mM Tris pH 8.0, 500 mM NaCl, 0.5 mM $MgCl_2$ | 0.1 µM |
| $WG[RG]_3WY/D_{30}$ heterotypic | 5 mM $WG[RG]_3WY$ (molecule-based)<br>10 mM $D_{30}$ (monomer-based) | 10 mM Tris pH 8.0, 15 mM NaCl, 0.5 mM $MgCl_2$ | 0.1 µM |
| $[RGRGG]_5/D_{30}$ | 1 mM $[RGRGG]_5$ (molecule-based)<br>10 mM $D_{30}$ (monomer-based) | 10 mM Tris pH 8.0, 15 mM NaCl, 0.5 mM $MgCl_2$ | 0.1 µM |
| $[RGXGG]_5/D_{100}$ | 2 mM $[RGXGG]_5$ (molecule-based)<br>10 mM $D_{100}$ (monomer-based) | 10 mM Tris pH 8.0, 15 mM NaCl, 0.5 mM $MgCl_2$ | 0.1 µM |
| $PDDA/D_{30}$ | 10 mM PDDA (monomer-based)<br>10 mM $D_{30}$ (monomer-based) | 10 mM Tris pH 8.0, 15 mM NaCl, 0.5 mM $MgCl_2$ | 0.1 µM |
| $H_{20}/D_{30}$ | 10 mM $H_{20}$ (monomer-based)<br>10 mM $D_{30}$ (monomer-based) | 10 mM acetate pH 5.0, 15 mM NaCl, 0.5 mM $MgCl_2$ | 0.1 µM |

| | | | |
|---|---|---|---|
| $R_{30}$ + $NaClO_4$ homotypic | 10 mM $R_{30}$ (monomer-based) | 10 mM Tris pH 8.0, 15 mM NaCl, 0.5 mM $MgCl_2$, 1 M $NaClO_4$ | 0.1 µM |
| $R_{10}$/citrate, $R_{10}$/$PPP_i$, $R_{10}$/trimesate, $R_{10}$/ATP and $K_{30}$/ATP | 10 mM (monomer-based) $R_{10}$ or $K_{30}$<br>5 mM (molecule-based) citrate, triphosphate, trimesate or ATP | 10 mM Tris pH 8.0, 15 mM NaCl, 0.5 mM $MgCl_2$ | 0.1 µM |
| 1:2 $K_{10}$/$D_{30}$ | 5 mM $K_{10}$ (monomer-based)<br>10 mM $D_{30}$ (monomer-based) | 10 mM Tris pH 8.0, 15 mM NaCl, 0.5 mM $MgCl_2$ | 0.1 µM |
| $[KG]_{15}$/$D_{30}$ | 20 mM (monomer-based) $[KG]_{15}$<br>10 mM $D_{30}$ (monomer-based) | 10 mM Tris pH 8.0, 15 mM NaCl, 0.5 mM $MgCl_2$ | 0.1 µM |
| $[KGG]_{10}$/$D_{30}$ | 35 mM $[KGG]_{10}$<br>10 mM $D_{30}$ (monomer-based) | 10 mM Tris pH 8.0, 15 mM NaCl, 0.5 mM $MgCl_2$ | DNA: 0.1 µM<br>RNA: 2.1 µM |
| $[GRGLW]_3$ and $[GRGLY]_3$ homotypic | 5 mM $[GRGLW]_3$ or $[GRGLY]_3$ | 50 mM HEPES pH 7.4, 2 M KCl, 15 mM NaCl, 0.5 mM $MgCl_2$ | 0.1 µM |
| NPM1+PEG homotypic | 30 µM NPM1<br>5 wt.% 10 kDa PEG | 10 mM Tris pH 8.0, 15 mM NaCl, 0.5 mM $MgCl_2$ | 0.1 µM |
| NPM1/pU | 30 µM NPM1<br>0.1 mg/mL pU | 20 mM Tris-HCl pH 7.2, 250 mM potassium glutamate, 15 mM NaCl, 0.5 mM $MgCl_2$ | 0.1 µM |
| FUS-SNAP low salt | 5 µM FUS-SNAP | 50 mM HEPES pH 7.4, 83.5 mM KCl, 15 mM NaCl, 0.5 mM $MgCl_2$ | 0.1 µM |
| FUS-SNAP high salt | 10 uM FUS-SNAP | 50 mM HEPES pH 7.4, 2.2 M KCl, 15 mM NaCl, 0.5 mM $MgCl_2$ | 0.1 µM |
| PGL-3 | 5 µM PGL-3 | 10 mM Tris pH 8.0, 75 mM KCl, 15 mM NaCl, 0.5 mM $MgCl_2$ | 0.4 µM |
| Histone H1/ssDNA | 0.5 mg/mL histone H1<br>0.125 mM ssDNA ($[ACTG]_3$) | 10 mM Tris pH 8.0, 15 mM NaCl, 0.5 mM $MgCl_2$ | 0.1 µM |
| $Ddx4^{N1}$ | 55 µM $Ddx4^{N1}$<br>10% PEG 10 kDa | 5 mM Tris pH 8.0, 75 mM NaCl, 0.5 mM $MgCl_2$ | 1 µM |

For the different ratios of $K_{30}$:$D_{30}$, the total peptide concentration in the sample was kept the same, such that a 2:1 or 1:2 ratio had 12.3 mM (monomer-based) of one peptide and 6.7 mM of the other, a 1.5:1 or 1:1.5 ratio had 12 mM of one peptide and 8 mM of the other, and a 1:1 ratio had 10 mM of each peptide. A similar procedure was used for the different percentages of $[RGYGG]_5$ in $[RGRGG]_5$/$[RGYGG]_5$/$D_{100}$ condensates, where the total concentration of $[RGRGG]_5$ + $[RGYGG]_5$ was kept at 2 mM (molecule-based).

Control samples without condensates were prepared in a similar way at the same final buffer and salt concentrations, but the peptides/proteins were omitted.

##### 1.3.3. Control samples: mismatched strands, alternative FRET pairs, other nucleic acid lengths

Control samples with mismatched strands, alternative FRET pairs or other nucleic acid lengths were prepared at the same concentrations and under the same conditions as the 10-mer Cy3/Cy5 reference samples. For the mismatched strands control, a Cy5 12-mer and Cy3 10-mer (Supplementary Table 1) were used, which have a non-complementary sequence and the fluorescent labels are on the 3’ end of both nucleic acids, meaning that even if they would partially align, the FRET sensors would be on opposite ends. As alternative FRET pairs, a 10-mer Cy3/BHQ2 pair was used for both DNA and RNA and a 10-mer AF488/AF594 DNA was tested. Different nucleic acid lengths of 8, 10 and 12 bp were tested.

#### 1.4. FRET measurement by confocal microscopy

##### 1.4.1. General FRET confocal procedure

Generally, samples were imaged in 18-well chambered µ-slides with glass bottom (Ibidi GmbH, Germany), which were modified in advance by cleaning them in a plasma cleaner, modifying for 24 hours using 0.01 mg/mL PLL-*g*-PEG (SuSoS AG) in Milli-Q and subsequently cleaning with Milli-Q and drying with pressurized air. $R_{30}$ homotypic condensates, PGL-3 condensates and FUS-SNAP condensates were imaged in 6-channel µ-slides $VI^{0.4}$ with bioinert surface modification (Ibidi GmbH, Germany), as they wetted the PLL-*g*-PEG-modified surface. $[GRGLW]_3$ and $[GRGLY]_3$ condensates were imaged in 6-channel µ-slides VI with untreated polymer bottom (Ibidi GmbH, Germany). Samples without condensates were imaged in 6-channel µ-slides $VI^{0.4}$ with bioinert surface modification (Ibidi GmbH, Germany).

Before image acquisition, 50 µL condensate suspension was transferred to the well and incubated for at least 5 minutes to allow droplets to settle on the surface. In all cases, triplicate samples and controls were added to separate coverslips to avoid heating during measurement of a neighbouring sample.

FRET efficiencies of dsRNA or dsDNA with a Cy3/Cy5 FRET pair were determined inside condensates using a Leica Sp8x laser scanning confocal microscope equipped with a white-light laser, HyD detectors and a 100× magnification oil-immersion objective and the whole setup was incubated at 29 – 30 °C. Images were recorded at a line scanning speed of 50 Hz, zoom factor 4.0, a pinhole of 3.0 AU, without averaging or accumulation and saved in 16-bit 256×256 pixels format.

FRET efficiencies in absence of condensates were determined in a similar way, but using a 10× magnification objective, higher laser power, a line scanning speed of 10 Hz, zoom factor 1.00, a pinhole of 3.0 AU, without averaging or accumulation and images were saved in 16-bit 16×16 pixels format. To find the right *z*-position for the samples, the edge of the channel was put in focus, and this height was used to measure the FRET efficiency inside the channel.

The Cy3 donor was excited at 514 nm and its emission was collected between 555 – 620 nm. FRET emission from the Cy5 acceptor was collected between 650 – 750 nm. The Cy5 acceptor was excited at 633 nm and its emission collected between 650 – 750 nm. Three fluorescence channels were recorded for each image:

$DD_{obs}$ = observed Cy3 donor emission after Cy3 donor excitation

$DA_{obs}$ = observed Cy5 acceptor emission after Cy3 donor excitation (FRET)

$AA_{obs}$ = observed Cy5 acceptor emission after Cy5 acceptor excitation

To correct for the overlap between the emission and excitation wavelengths of the donor and acceptor, the DD, DA and AA measurements described above were also performed for samples containing only donor or only acceptor, with a non-labelled complementary nucleic acid strand and equivalent hardware settings as described above, from which $DD_{donor}$, $DA_{donor}$, $DA_{acceptor}$ and $AA_{acceptor}$ were obtained.

ImageJ was used to quantify the fluorescence intensities from the obtained images. Circular regions of interest (ROIs) were selected inside three different droplets per image, and for each ROI the average DD, DA and AA signal was quantified. The corrected FRET intensity was then calculated according to SI Equation 1:

$$\mathrm{E}_{CT} = \frac{\mathrm{DA}}{\mathrm{DA}+\mathrm{DD}} = \frac{\mathrm{DA_{obs}}-\alpha\cdot \mathrm{DD_{obs}}-\beta\cdot \mathrm{AA_{obs}}}{\mathrm{DD_{obs}}+(\mathrm{DA_{obs}}-\alpha\cdot \mathrm{DD_{obs}}-\beta\cdot \mathrm{AA_{obs}})}$$

*SI Equation 1*

With the correction terms calculated according to SI Equation 2 and SI Equation 3:

$$\alpha = \frac{\mathrm{DA_{donor}}}{\mathrm{DD_{donor}}} \quad \text{and} \quad \beta = \frac{\mathrm{DA_{accept}}}{\mathrm{AA_{accept}}}$$

*SI Equation 2 & 3*

Correction terms were determined for three ROIs in three images of duplicate measurements. Using the average correction terms, the corrected FRET efficiency was determined per ROI in the images of samples with both donor and acceptor. For each system, samples were prepared in triplicate and for each replicate three images were recorded, for which three ROIs were measured, resulting in 27 measurements per system.

ΔFRET values were calculated by subtracting the corrected FRET efficiency of the respective buffer condition from the corrected FRET efficiency measured inside the condensates.

##### 1.4.2. Control experiments 10-mer RNA at 38 °C

A set of control experiments for 10-mer RNA was measured at 38 °C to lower the $T_m$ and corresponding FRET signal in buffer to the point where the duplex is no longer fully associated, and FRET efficiency in buffer is below the maximum value of around 0.8, such that a possible increase in FRET efficiency in the condensates can be observed. For these measurements, the Leica Sp8x laser scanning confocal microscope was incubated at 38 °C. Samples were prepared as usual, but after the two-minute 95 °C heating step, the samples were left to equilibrate inside the 38 °C microscope chamber, after which they were transferred to a thermoshaker set to 45 °C, while other samples were measured. After addition of peptides and transfer to the microscopy µ-well slide, the slide was incubated on the microscope at 38 °C for 5 minutes before imaging.

#### 1.5. Measurement of melting temperatures inside condensates

Samples were prepared as described in the Methods section and SI Section 1.3 and immediately loaded into a temperature-controlled flowcell as described in ref.[4], sealed with two-component silicone glue Twinsil (Picodent), and allowed to equilibrate at 20 °C for 5-10 minutes before the first measurement. Flowcells were constructed with a $22 \times 22 \times 0.17$ $mm^3$ PEGylated coverslip and a $75 \times 25 \times 1$ $mm^3$ sapphire slide as bottom and top surfaces, respectively, using parafilm strips as spacers. Proportional-integral-derivative (PID)-controlled Peltier elements affixed to the sapphire slide enabled regulation of flowcell temperature, as previously described.[5] The sapphire, coverslip and spacers were adhered by heating the assembled flowcell to 50 °C for 2 min, then returning to 20 °C.

FRET efficiencies of dsDNA or dsRNA inside condensates at different temperatures were determined using a Zeiss LSM 780 NLO 2-photon inverted microscope equipped with an argon multiline 458, 488 and 514 nm laser, a HeNe 633 nm laser, MBS Twingate 458/514 and 488/561/633 scan heads, confocal PMTs and a Zeiss Plan Apo 63× (1.4 NA) oil-immersion objective. Images were recorded at a line scanning speed of 4 Hz, zoom factor 5.7, a pinhole of 1 AU, without averaging or accumulation and saved in 16-bit 264×264 pixels format. Laser power and gain were optimized per condensate condition.

FRET efficiencies in absence of condensates were determined in a similar way, but using a Zeiss Plan Apo 10× (0.45 NA) Air objective, higher laser power, a line scanning speed of 4 Hz, zoom factor 5.7, a pinhole of 1.56 AU, without averaging or accumulation and images were saved in 16-bit 264×264 pixels format. To find the right *z*-position for the samples, a small air bubble between the coverslip and the parafilm was put in focus, and this height was used to measure the FRET efficiency inside the channel.

FRET efficiencies were recorded and calculated in a similar manner as described in SI Section 1.4.1: the Cy3 donor was excited at 514 nm and its emission was collected between 554 – 621 nm. FRET emission from the Cy5 acceptor was collected between 650 – 750 nm. The Cy5 acceptor was excited at 633 nm and its emission collected between 650 – 750 nm. Correction samples containing only donor or only acceptor with a non-labelled complementary strand were measured at 20 °C to obtain the correction factors α and β.

Because the PMT detectors had a higher background signal than the Leica HyD detectors used for other experiments, background images were recorded for samples containing condensates without nucleic acids and for buffer without nucleic acids, at the specific laser power and gain settings that were used for the different samples. The average values per channel and setting were subtracted from the respective measurement data for the actual samples and the Cy3 only and Cy5 only control.

To probe the FRET efficiency at a range of temperatures, the sample was initially equilibrated at 20 °C, then left to equilibrate for 5 minutes at the lowest measurement temperature after which images were acquired. Subsequently, the temperature was increased in a step-wise fashion, while giving the sample 5 minutes equilibration time at each step before acquiring images. Finally, the sample was equilibrated at 20 °C again to test recovery of the FRET signal. Condensates were not observed to grow or shrink significantly at any of the probed temperatures.

Duplex melting temperatures were obtained by fitting the change in FRET efficiency to sigmoidal SI Equation 4, where *s* is the slope of the melting transition:

$$\mathrm{FRET}(T) = \mathrm{FRET}_{\mathrm{min}} + \frac{\mathrm{FRET}_{\mathrm{max}} - \mathrm{FRET}_{\mathrm{min}}}{1 + e^{(T - T_m/s)}}$$

*SI Equation 4*

To do the Van ‘t Hoff analysis, the FRET melting curves were normalized by setting the average FRET signal at the lowest temperature to 1 and the average FRET signal at the highest temperature to 0. We assumed that at the maximum FRET value (at the lowest temperature), the DNA was fully duplexed, while at the minimum FRET value (at the highest temperature), it was fully dissociated. Therefore, at the lowest temperature, the duplex concentration is maximum and equal to $[\mathrm{ds}] = [\mathrm{DNA}]_{\mathrm{tot}}/2$ where $[\mathrm{DNA}]_{\mathrm{tot}} = 0.2\ \mathrm{\mu M}$ for the samples with condensates (0.1 μM of each DNA strand) and $[\mathrm{DNA}]_{\mathrm{tot}} = 0.8\ \mathrm{\mu M}$ for the buffer samples (0.4 μM of each DNA strand), while at the highest temperature, $[\mathrm{ds}] = 0$. The concentration of single-stranded DNA per strand was calculated following conservation of mass: $[\mathrm{ssCy3}] = [\mathrm{ssCy5}] = [\mathrm{NA}]_{\mathrm{tot}}/2 - [\mathrm{ds}]$.

The equilibrium constant $K$ for the duplex dissociation reaction:

$$\mathrm{ds} \rightleftharpoons \mathrm{ssCy3} + \mathrm{ssCy5}$$

*SI Equation 5*

was calculated according to SI Equation 6, assuming equal concentrations of the Cy3- and Cy5-ssDNA:

$$K = \frac{[\text{ssDNA}]^2}{[\text{dsDNA}]\text{c}^\circ}$$ *SI Equation 6*

where $c^\circ$ is the standard concentration of 1 M.

For each FRET measurement at a certain temperature, $lnK$ and $1/T$ were calculated and the Gibbs free energy was calculated according to:

$$\Delta G^\circ = -RTlnK$$ *SI Equation 7*

where $R$ is the gas constant (8.31446 J $mol^{-1}$ $K^{-1}$).

The enthalpic and entropic contribution to duplex dissociation were then calculated by creating a Van ‘t Hoff plot ($lnK$ vs. $1/T$) and calculating $\Delta H^\circ$ and $\Delta S^\circ$ from the slope and intercept of the linear regression:

$$lnK = -\frac{\Delta H^\circ}{R} \cdot \frac{1}{T} + \frac{\Delta S^\circ}{R}$$ *SI Equation 8*

#### 1.6. Differential scanning calorimetry

Samples were prepared in 25 mM HEPES pH 7.5 without salt or 25 mM HEPES pH 7.5 with 15 mM NaCl and 0.5 mM $MgCl_2$. Double-stranded oligonucleotides (dsDNA or dsRNA) were prepared at stock concentrations of 100 mM in the appropriate buffer and annealed by a thermal cycle at 95°C for 10 minutes and 1 cycle of 5 minutes each at 85, 75, 65, 55, 45, 35, 25, 15, 4 °C and stored at 4 °C until used.

Duplex DSC samples were prepared by diluting dsDNA or dsRNA to 10 µM in buffer. Coacervate-containing DSC samples were prepared by adding 10 µM dsDNA or dsRNA in buffer, followed by the addition of 10 mM $K_{30}$ (monomber-based) or 5 mM $WG[RG]_3WY$ (molecule-based) and 10 mM $D_{30}$ (monomer-based). The resulting solution was gently mixed with the pipette tip until it turned turbid.

DSC experiments were performed on a Malvern MicroCal PEAQ-DSC. Measurements were recorded from 10 to 100 °C at a scan rate of 90 ºC/hour, with a pre-scan thermostat of 10 minutes, and no post-thermostat scan. The sensitivity was set to medium. For each experiment, a sequence was set up with two buffer scans, then two sample scans, and a final buffer scan to ensure a return to baseline.

Analysis was performed using the PEAQ-DSC software analysis tool. Raw plots were treated by subtracting the appropriate buffer scan, then baselined following a spline model, and fitted using a two-state model to extract the transition temperature, corresponding to the duplex melting temperature ($T_m$).

#### 1.7. Molecular dynamics simulations

##### 1.7.1. All-Atom Molecular Dynamics Simulations

All MD simulations were performed using GROMACS 2022.[6] The initial structures of the RNA and DNA duplexes (dsRNA and dsDNA), with sequences ACCUUGUUCC/GGAACAAGGU and ACCTTGTTCC/GGAACAAGGT, respectively, were generated using AlphaFold3.[7] The corresponding single-stranded RNA and DNA molecules (ssRNA and ssDNA) had the sequences ACCUUGUUCC and ACCTTGTTCC, respectively. The nucleic acid duplexes were modelled using the DES-Amber force field developed by Shaw and co-workers.[8] Each starting configuration was placed in a rhombic dodecahedral simulation box with a volume of approximately 150 $nm^3$.

To model the condensate environments, peptides were introduced into the simulation boxes using the `gmx insert-molecules` tool. Specifically, the $K_5/D_5$ and $R_5/D_5$ systems contained 10 $K_5$ and 10 $D_5$ peptides, and 10 $R_5$ and 10 $D_5$ peptides, respectively, whereas the $WG[RG]_3WY$ system contained five $WG[RG]_3WY$ peptides. The initial structures of $K_5$, $D_5$, $R_5$ and $WG[RG]_3WY$ were generated using the LEaP program from AmberTools18.[9] Following peptide insertion, the systems were solvated with water and neutralized by adding NaCl to achieve a final salt concentration of 0.1 M.

A first 100 ps equilibration was run in NVT ensemble (T=300 K) followed by 100 ps NPT simulation (T=300 K, P = 1 bar) controlling temperature and pressure respectively by means of the v-rescale[10] and the Parrinello-Rahman[11] schemes. For all simulations, periodic boundary conditions were applied, and long-range electrostatic interactions were evaluated by using the particle mesh Ewald algorithm[12] with a cutoff of 1 nm for the real space interactions, while van der Waals interactions were computed by using a cutoff distance of 1 nm. All bond lengths were constrained by using LINCS,[13] allowing for a time step of 2 fs for the integration of the equations of motion.

Production MD simulations were performed for 1 μs for each system in the $K_5/D_5$, $R_5/D_5$ and $WG[RG]_3WY$ environments. All systems were simulated in triplicate, yielding a total aggregate simulation time of 36 μs (4 nucleic acid systems × 3 environments × 3 independent replicas × 1 μs).

##### 1.7.2. Molecular Dynamics Analysis:

All trajectory analyses were performed using GROMACS 2022[6] unless otherwise stated.

**Contact Analysis.** The number of contacts per nucleotide with peptide residues was quantified using the `gmx pairdist` tool. Two residues were considered in contact when at least one pair of heavy atoms was within 0.4 nm. For the $K_5/D_5$ and $R_5/D_5$ systems, only contacts involving the $K_5$ and $R_5$ residues were considered. Within nucleic acid residues, O3′ and O5′ atoms were assigned to the phosphate group to which they are covalently bound. Analysis was restricted to the final 500 ns of each trajectory, with the preceding portion treated as equilibration. Contact counts were normalized per nucleotide, and reported values represent the mean across three independent replicas; error bars denote the standard error of the mean (SEM).

**Hydrogen Bond Analysis.** Hydrogen bonds between nucleic acids (resolved by functional group: phosphate, sugar, and base) and peptide residues were identified using the `gmx hbond` tool with its default geometric criteria. Analysis was restricted to the final 500 ns of each trajectory, with the preceding portion treated as equilibration. The number of hydrogen bonds per nucleotide is reported as the mean across three independent replicas; error bars denote the SEM.

**Stacking Analysis.** Stacking interactions between nucleobases and aromatic or planar residues (arginine guanidinium, tryptophan indole, and tyrosine phenol ring) were identified based on three simultaneous geometric criteria[14,15] evaluated from the trajectory using MDAnalysis:[16] (i) the distance between the centroids of the base ring and the aromatic/planar group was below 0.6 nm; (ii) the angle between the two planes was below 35°, ensuring parallel orientation; and (iii) the angle between the inter-centroid vector and the base plane was between 20° and 160°, ensuring the aromatic group approaches from above or below rather than from the side. This triple criterion distinguishes geometrically relevant stacking configurations from incidental lateral proximities.

**Contact Lifetime Analysis**. The duration of each contact between a nucleotide functional group and a peptide residue was defined as the interval from the first frame in which any pair of heavy atoms falls within 0.38 nm to the first subsequent frame in which no pair of heavy atoms remains within 0.50 nm, following the approach of ref.[17] . This definition prevents artificial fragmentation of contacts due to thermal fluctuations at the boundary distance. Contact durations computed across the three independent replicas were pooled into a single dataset to maximize sampling statistics, particularly in the long-lifetime tail of the distribution.

**Visualization**. Representative trajectory snapshots were rendered using the Mol* (Molstar) molecular visualization toolkit.[18]

#### 1.8. Critical salt concentration measurements

12-mer DNA and RNA ($[ACTG]_3$ / $[rArCrUrG]_3$ and complementary) stocks were prepared in TE buffer as described in SI Section 1.3.1, but at 10 mM final nucleic acid concentration. Samples were prepared by dissolving 0.75 mM of total oligonucleotide in 10 mM Tris pH 8.0, 0.5 mM $MgCl_2$ in nuclease-free water, with varying NaCl concentrations. Varying initial NaCl concentrations ranging from 0-500 mM – depending on the stability of the condensates – were used to be able to accurately measure the CSC through titrating in additional NaCl, by starting at an NaCl concentration closer to the CSC. Samples were vortexed, heated to 95 °C for two minutes and left to cool down to room temperature for at least half an hour. Cationic peptides were added at the following concentrations, generating a total volume of 50 µL: 10 mM (monomer) $K_{30}$, 20 mM (monomer) $[KG]_{15}$, 35 mM (monomer) $[KGG]_{10}$ or 48 mM (monomer) $[KGGG]_7KG$, to keep the total lysine concentration constant.

Immediately after, samples were vortexed briefly and added to a 384-well plate (BRANDplate, black, transparent bottom) and the absorbance at 600 nm was measured on a NEPHELOstar microplate nephelometer (BMG Labtech) equipped with an automated injector. After every read-out, 1 µL of NaCl (0.25 – 5 M stock, depending on condensate stability) was added to the samples and the samples were mixed by shaking for 15 s at 200 rpm. A total of 19 or 29 readouts were made, keeping the cycle time constant at 90 s. All measurements were made in triplo.

The critical salt concentration was determined by plotting the turbidity as a function of NaCl concentration in the sample, fitting a sigmoidal curve with appropriate ranges and taking the 95% infliction point using a Python script.

### 2. Supplementary data

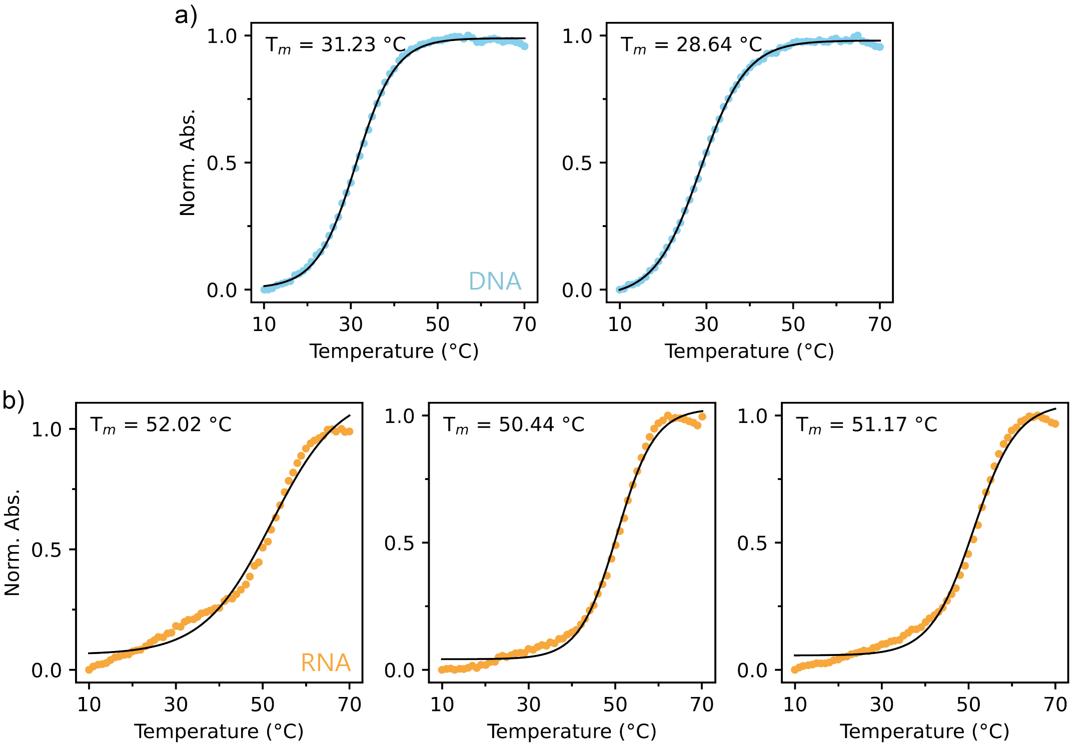



**Supplementary Figure 1:** Melting curves of **a)** dsDNA and **b)** dsRNA measured by UV-Vis absorbance at 260nm, fitted to Equation 1 (Methods, main text).

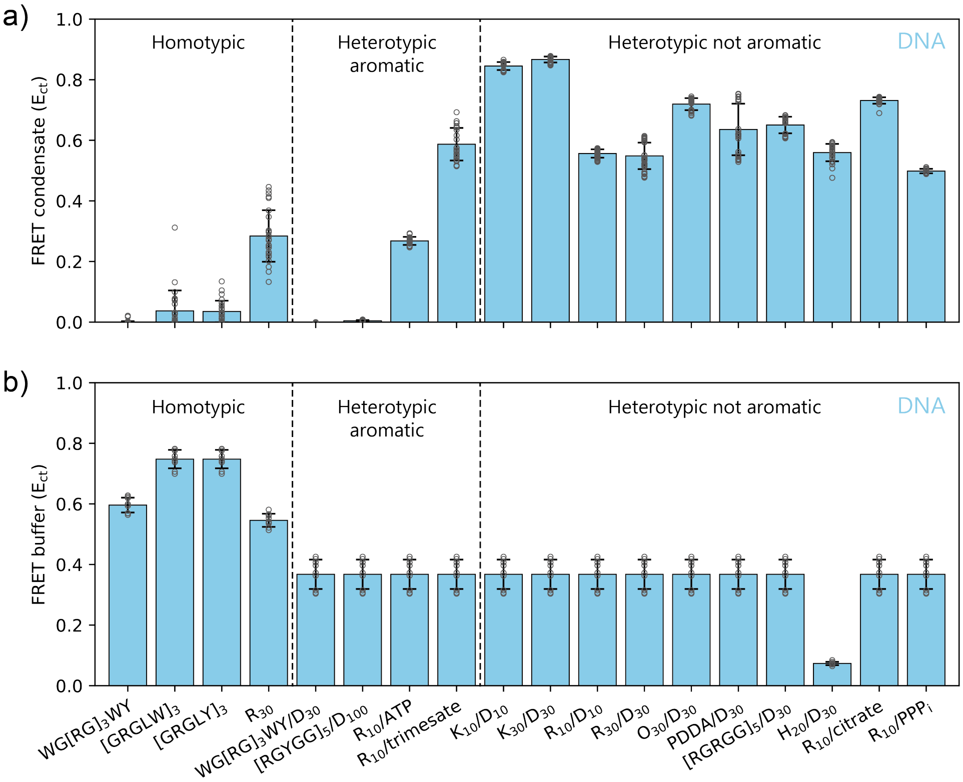



**Supplementary Figure 2**: Corrected FRET efficiency of 10-mer DNA **a)** inside the dense phase of different model condensates, **b)** in the corresponding buffers used to make the condensate samples (Supplementary Table 2). The standard buffer is 10 mM Tris pH 8.0, 15 mM NaCl, 0.5 mM $MgCl_2$.

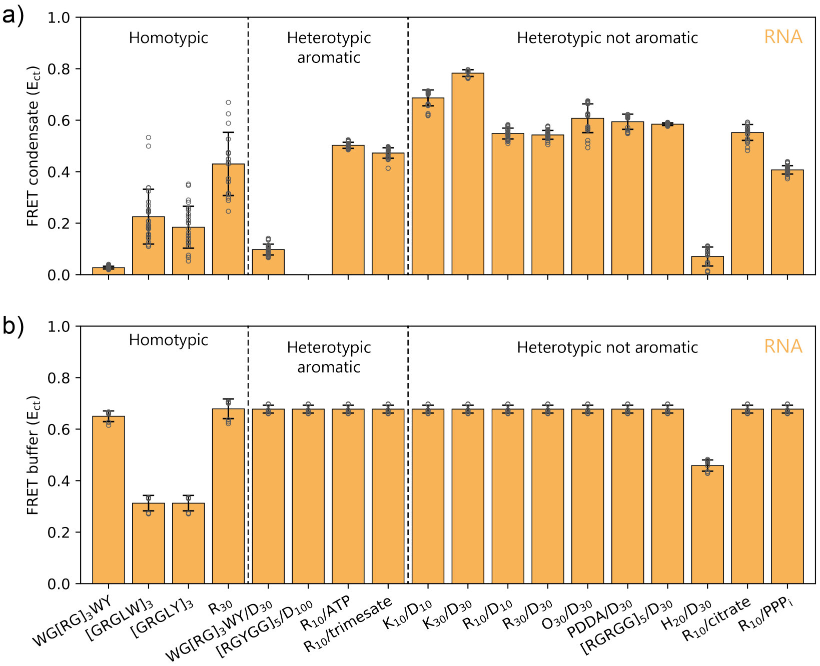


**Supplementary Figure 3**: Corrected FRET efficiency of 10-mer RNA (a) inside the dense phase of different model condensates, (b) in the corresponding buffers used to make the condensate samples (Supplementary Table 2). The standard buffer is 10 mM Tris pH 8.0, 15 mM NaCl, 0.5 mM $MgCl_2$. For $[GRGLW]_3$ and $[GRGLY]_3$, the absolute FRET is low, but the ΔFRET is only moderately negative because the absolute FRET in the respective 2 M KCl buffer was also low.

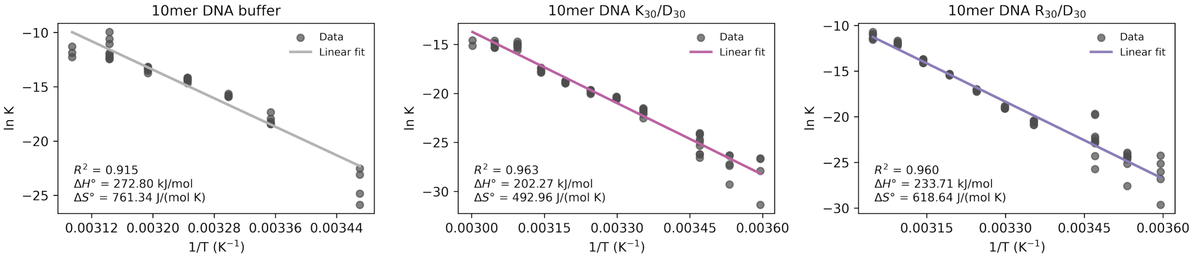


**Supplementary Figure 4**: Van ‘t Hoff plots for the FRET-based melting analysis of 10-mer DNA in $K_{30}/D_{30}$ and $R_{30}/D_{30}$ condensates and in buffer, based on the data from Figure 2f.

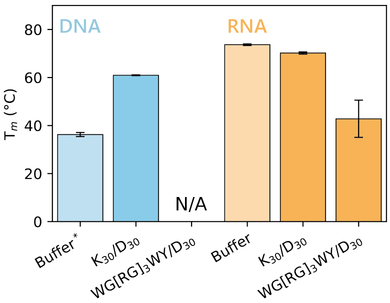


**Supplementary Figure 5**: Bulk melting temperature measurements by differential scanning calorimetry (DSC) show DNA duplex stabilization in presence of $K_{30}/D_{30}$ condensates and strong destabilization in presence of $WG[RG]_3WY/D_{30}$ condensates. For RNA, mild destabilization is observed with $K_{30}/D_{30}$ condensates and strong destabilization is observed in presence of $WG[RG]_3WY/D_{30}$ condensates. Since DSC measures the total sample (condensate + dilute phase) the resulting $T_m$‘s are a weighted average of the respective $T_m$‘s in the condensate and dilute phase. ‘N/A’ for DNA in $WG[RG]_3WY/D_{30}$ condensates means that the $T_m$ was too low to be measured. Measurements were performed with 10 μM nucleic acid in 25 mM HEPES pH 7.5, without NaCl or $MgCl_2$, to be in a measurable melting temperature range. *For DNA without condensates, the $T_m$ was too low to be measured in absence of NaCl or $MgCl_2$. The reported value is in presence of 15 mM NaCl and 0.5 mM $MgCl_2$.

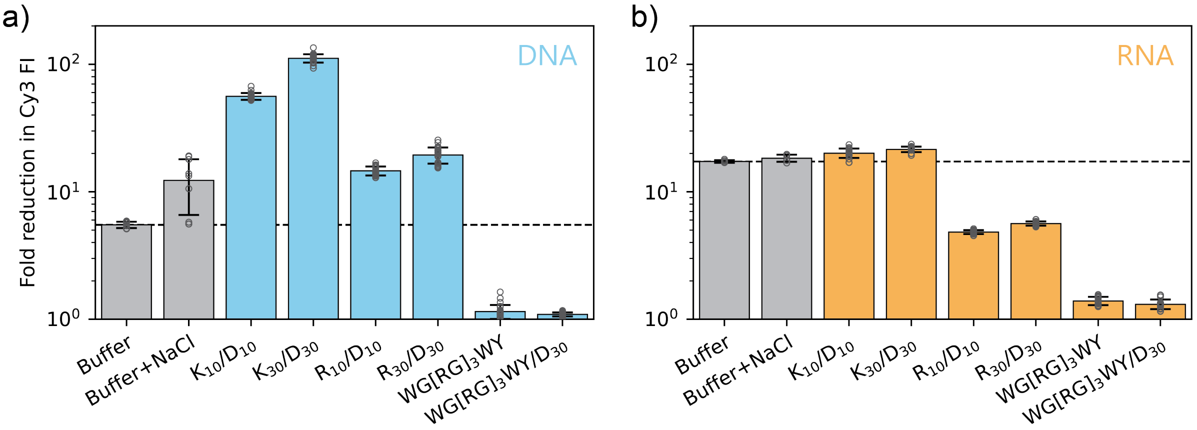


**Supplementary Figure 6:** Fold reduction $\left(\frac{\mathrm{FI}_{\mathrm{Cy3\ only}}}{\mathrm{FI}_{\mathrm{sample}}-\mathrm{FI}_{\mathrm{BHQ2\ only}}}\right)$ in Cy3 fluorescence intensity for 10-mer DNA and RNA with a Cy3/BHQ2 FRET quencher pair in different condensates, showing a similar trend as for the Cy3/Cy5 FRET pair. ‘Buffer+NaCl’ indicates the buffer for the $WG[RG]_3WY$ condensates; the normal ‘Buffer’ was used for the other samples in the plot.

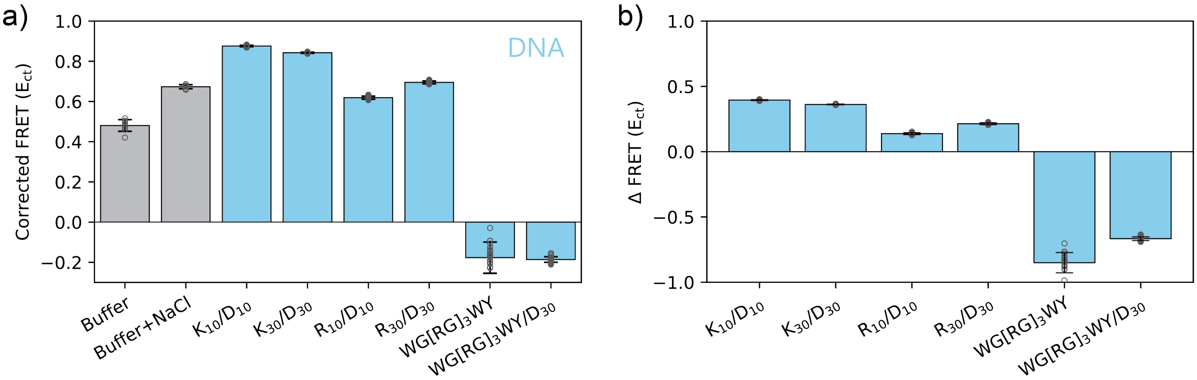


**Supplementary Figure 7:** Corrected FRET efficiency for 10-mer DNA with AF488/AF594 FRET pair in different condensates, showing a similar trend as for the Cy3/Cy5 FRET pair. AF488 seems to be quenched in $WG[RG]_3WY$ condensates: it gives a very low fluorescence even in absence of AF594 donor, and a high uncorrected FRET in presence of AF594 (0.52 in both $WG[RG]_3WY$ homotypic and $WG[RG]_3WY/D_{30}$). Nevertheless, the $\alpha$ correction factor is also high, and compensates for this effect. ‘Buffer+NaCl’ indicates the buffer for the $WG[RG]_3WY$ condensates; the normal ‘Buffer’ was used for the other samples in the plot.

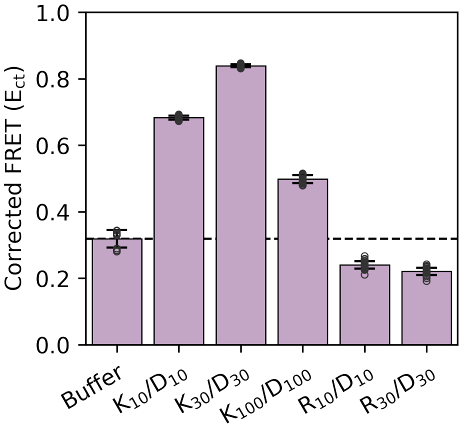


**Supplementary Figure 8:** Corrected FRET efficiency of a DNA-RNA hybrid inside condensates. Typical samples were prepared with 0.1 μM of both nucleic acid strands, 10 mM (monomer-based) of each peptide, 15 mM NaCl and 0.5 mM $MgCl_2$ in 10 mM Tris pH 8.0.

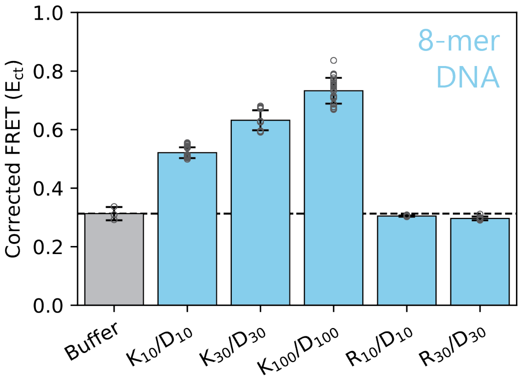



**Supplementary Figure 9:** A similar trend in DNA duplex (de)stabilization by heterotypic condensates is observed for an 8-mer $[ACTG]_2$ DNA. Duplex stabilization by heterotypic condensates is more obvious for the 8-mer DNA, showing a clear trend in stabilization with longer $K_n$. The FRET intensity for the 8-mer buffer sample is uncorrected.

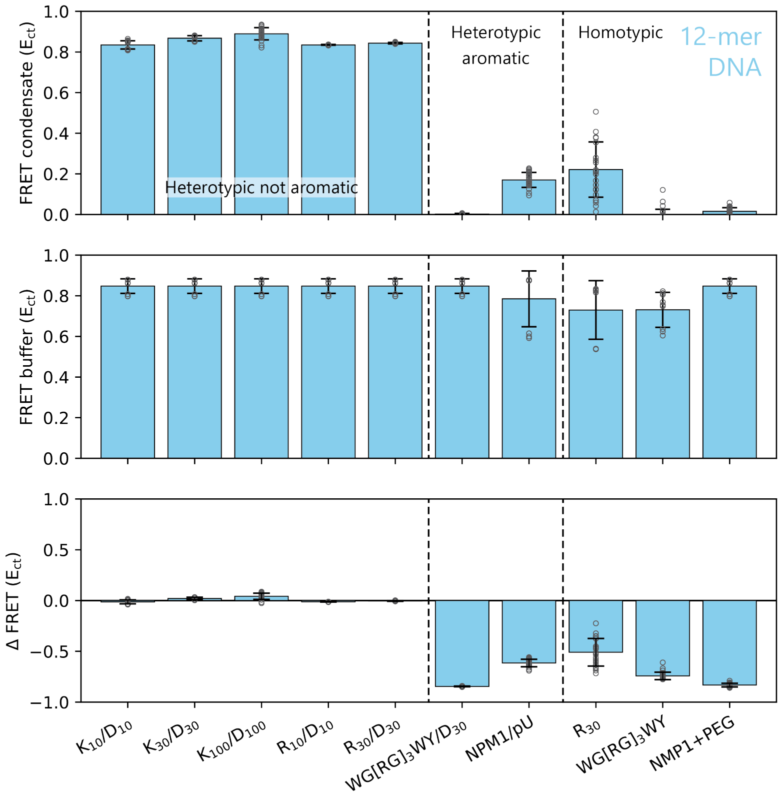



**Supplementary Figure 10:** A similar trend in DNA duplex (de)stabilization by condensates is observed for a 12-mer $[ACTG]_3$ DNA. (top) Corrected FRET signal in condensates, (middle) corrected FRET signal in the respective buffers, (bottom) ΔFRET between the condensate and buffer.

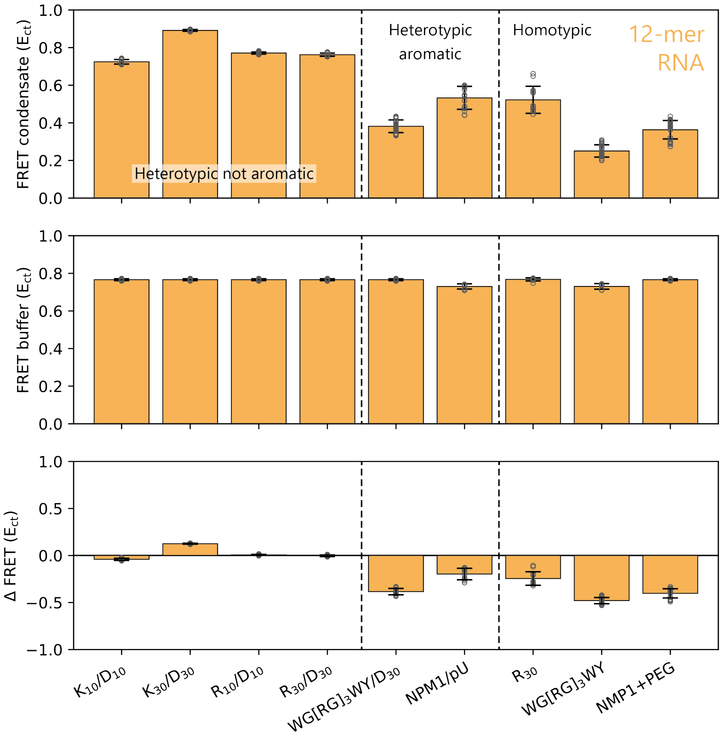


**Supplementary Figure 11:** A similar trend in RNA duplex (de)stabilization by condensates is observed for a 12-mer $[rArCrUrG]_3$ RNA. (top) Corrected FRET signal in condensates, (middle) corrected FRET signal in the respective buffers, (bottom) ΔFRET between the condensate and buffer.

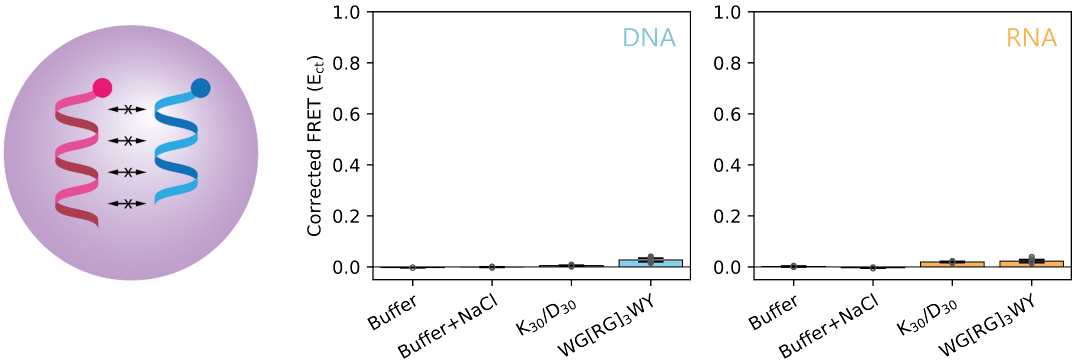


**Supplementary Figure 12:** Corrected FRET efficiency of a non-complementary Cy5 12-mer and Cy3 10-mer (Supplementary Table 1) in different condensates. ‘Buffer’ is the buffer used for the $K_{30}/D_{30}$ heterotypic condensates, ‘Buffer + NaCl’ is the buffer used for the $WG[RG]_3WY$ homotypic condensates.

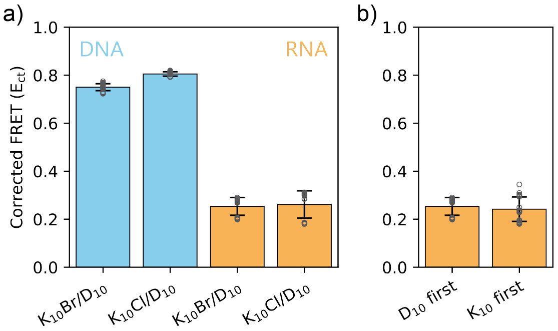


**Supplementary Figure 13:** The corrected FRET efficiency of DNA (blue) and RNA (grey) inside $K_{10}/D_{10}$ condensates is not affected by **a)** the type of polycation counterion used to make them ($K_{10}Cl$ or $K_{10}Br$) or **b)** by the order of addition of the polycation and polyanion.

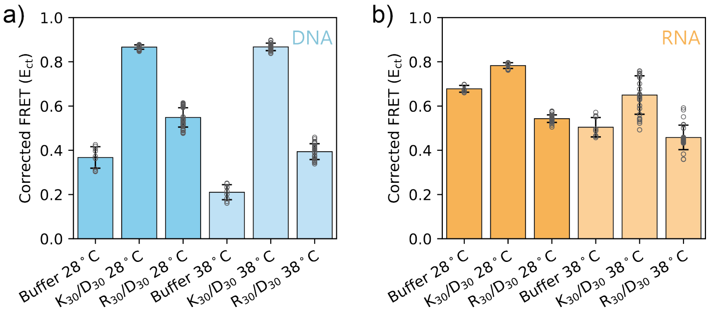


**Supplementary Figure 14:** Comparison of corrected FRET efficiencies at 28 and 38 °C, showing a minimal decrease in FRET efficiency.

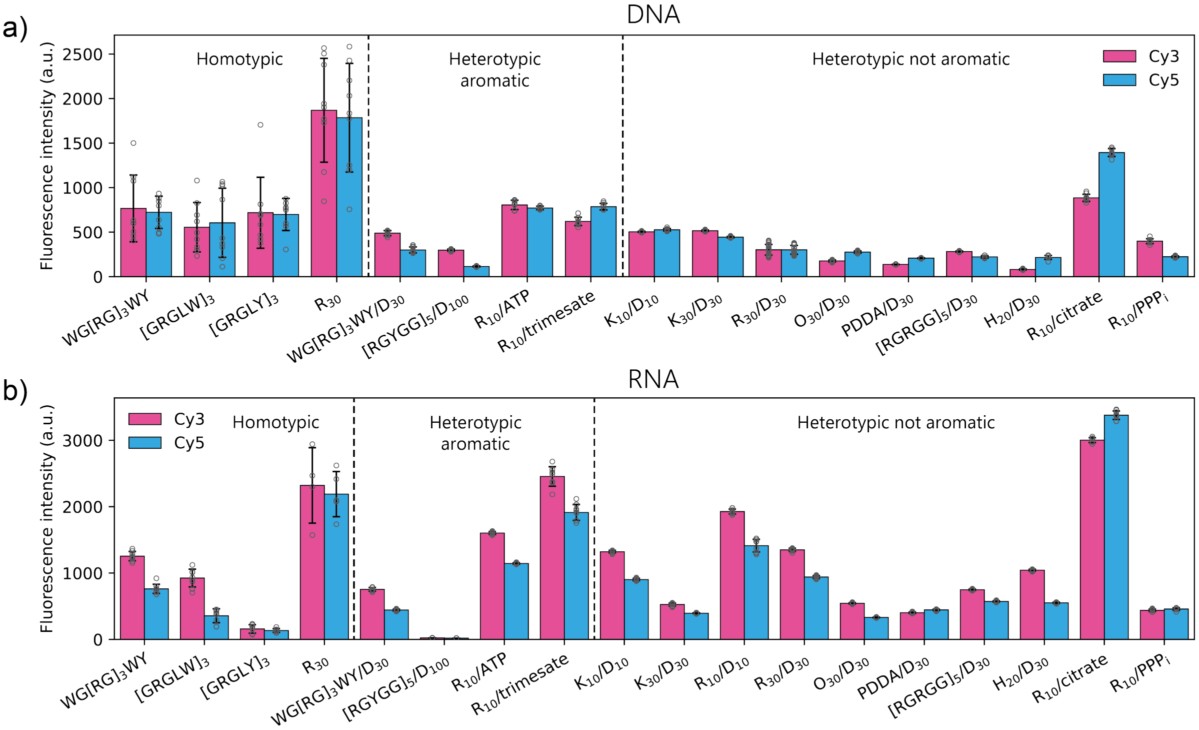


**Supplementary Figure 15:** Fluorescence intensities inside different condensates for **a)** DNA 10-mer and **b)** RNA 10-mer as a proxy for local concentration, using a non-labelled complementary strand. The data shows that FRET efficiency inside different condensates is not directly correlated with local nucleic acid concentration.

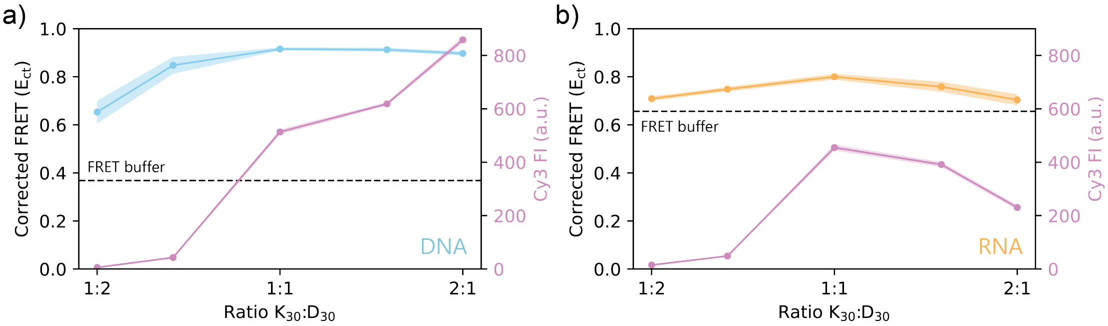


**Supplementary Figure 16:** Local nucleic acid concentration and FRET efficiency are not directly linked in heterotypic condensates with different ratios of oppositely charged components. Corrected FRET efficiency and Cy3 fluorescence intensity of 10-mer **a)** DNA and **b)** RNA inside $K_{30}/D_{30}$ condensates prepared at different ratios of $K_{30} : D_{30}$. The total peptide concentration was kept constant at 20 mM. Cy3 fluorescence intensities are taken from control samples that contained Cy3-labelled nucleic acid and a non-labelled complementary strand. Data shows that while the uptake of Cy3-labelled nucleic acid changes drastically for different $K_{30} : D_{30}$ ratios, the FRET efficiency stays rather constant, except for DNA at a large excess of $D_{30}$.

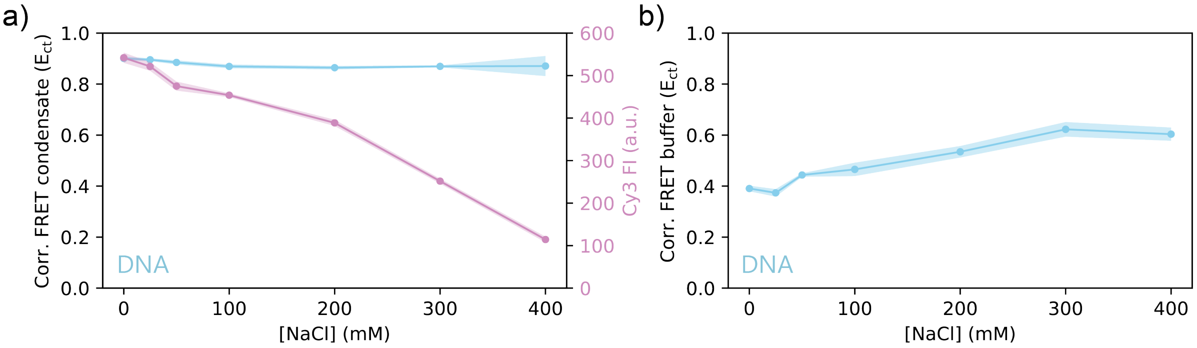


**Supplementary Figure 17:** Local nucleic acid concentration and FRET efficiency are not directly linked in heterotypic condensates that are gradually destabilized by increased NaCl concentration. **a)** Corrected FRET efficiency and Cy3 fluorescence intensity of 10-mer DNA inside $K_{30}/D_{30}$ condensates prepared at different NaCl concentrations. Cy3 fluorescence intensities are taken from control samples that contained Cy3-labelled nucleic acid and a non-labelled complementary strand. Data shows that while the uptake of Cy3-labelled nucleic acid drops drastically for increasing NaCl concentrations, the FRET efficiency stays constant. **b)** Corrected FRET efficiency of the 10-mer DNA in buffer at increasing NaCl concentration.

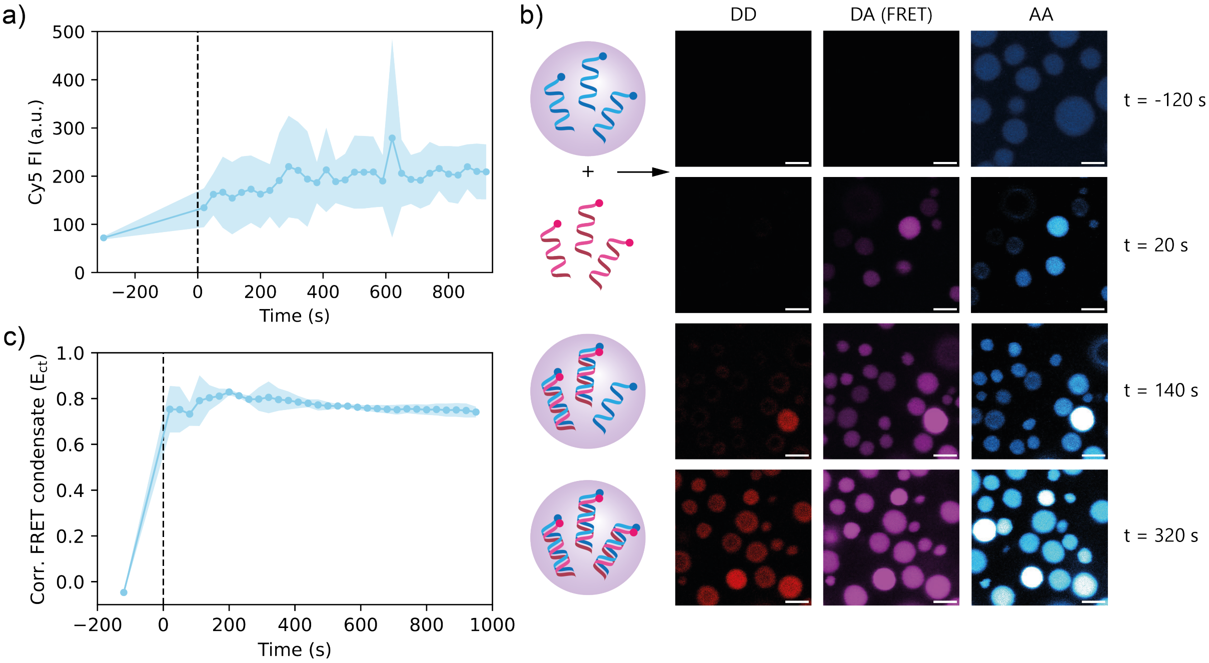


**Supplementary Figure 18:** Dynamics of hybridization and uptake upon addition of complementary DNA strand. **a)** Quantified data of Figure 2j, where $K_{30}/D_{30}$ condensates were incubated with Cy5 10-mer DNA, and a complementary non-labelled strand was added at t=0 s, resulting in an increase in Cy5 fluorescence intensity inside the condensates due to favourable uptake of the duplex. **b,c)** Addition of Cy3-labelled 10-mer to $K_{30}/D_{30}$ condensates at t=0 s, which were incubated with the complementary Cy5 10-mer DNA, showing that the equilibrium FRET efficiency is reached almost instantaneously, while the duplex uptake (and concomitant fluorescent intensity) does still increase over the first 300 s, and stabilizes afterwards.

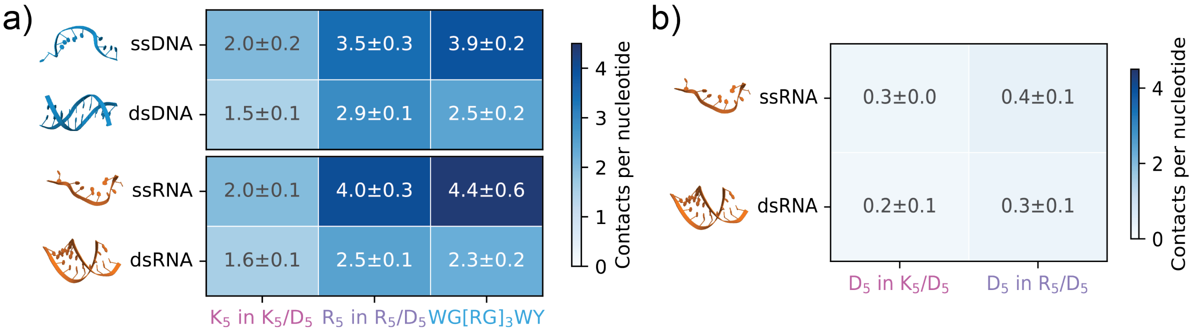


**Supplementary Figure 19**: **a)** Total number of interactions of positively charged peptides with single-stranded and double-stranded DNA and RNA inside $K_5/D_5$, $R_5/D_5$ and $WG[RG]_3WY$ condensates, according to Figure 3a, with standard error of the mean of three replicates. **b)** Total number of interactions of $D_5$ with single-stranded and double-stranded RNA in $K_5/D_5$ and $R_5/D_5$ condensates, showing that $D_5$ does not significantly interact with nucleic acids in our MD-simulations.

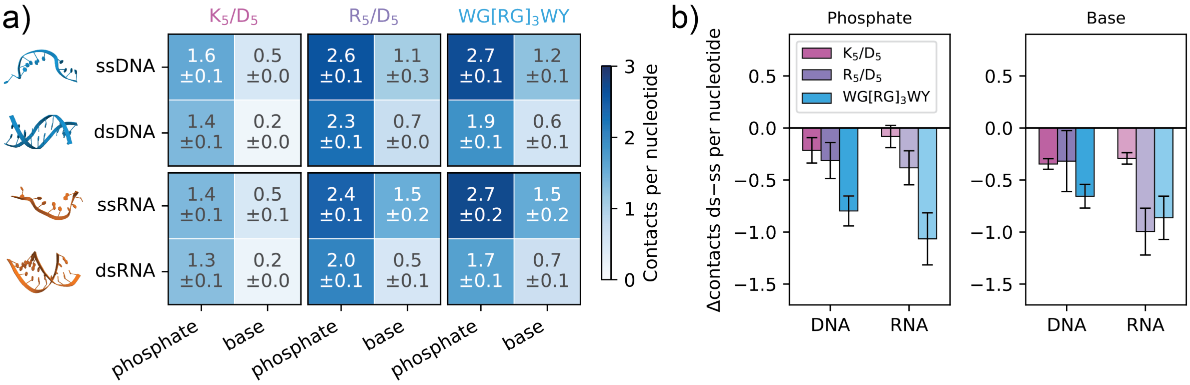


**Supplementary Figure 20**: **a)** Interactions per site from Figure 3d with standard error of the mean of three replicates. **b)** Difference in number of nucleic acid-peptide contacts between the double-stranded and single-stranded state at the phosphate and base, normalized per nucleotide, from the MD-simulations.

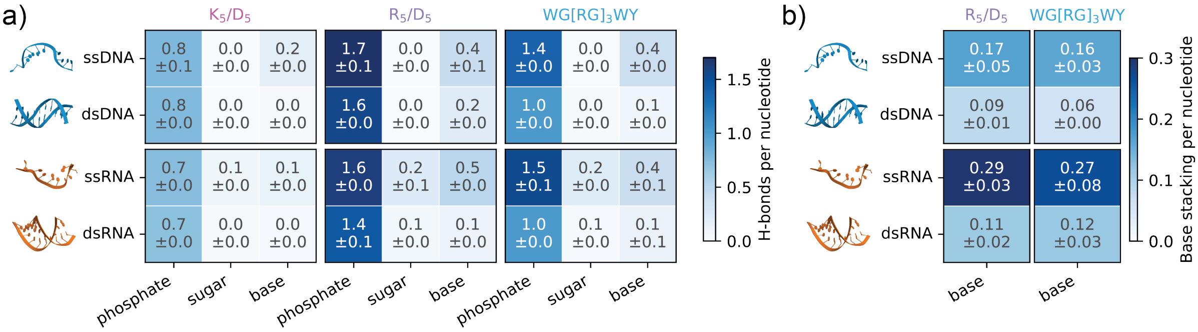


**Supplementary Figure 21**: **a)** Number of hydrogen-bond interactions with the phosphate and nucleobase, and **b)** stacking interactions with the nucleobase for different nucleic acid hybridization states in MD-simulations of different condensates. For $K_5/D_5$ condensates, no stacking interactions could be quantified, as lysine cannot form stacking interactions. Errors represent the standard error of the mean of three replicates.

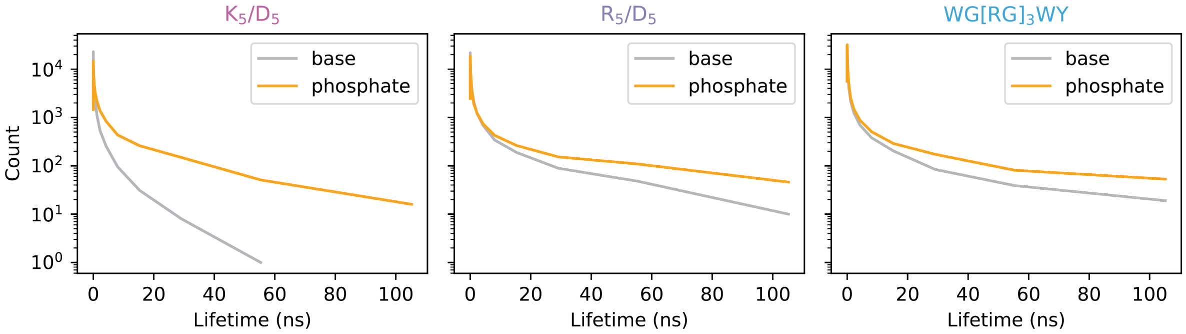


**Supplementary Figure 22**: MD-simulations show that $K_5$ is not able to form long-lived interactions with the nucleobases of ssRNA.

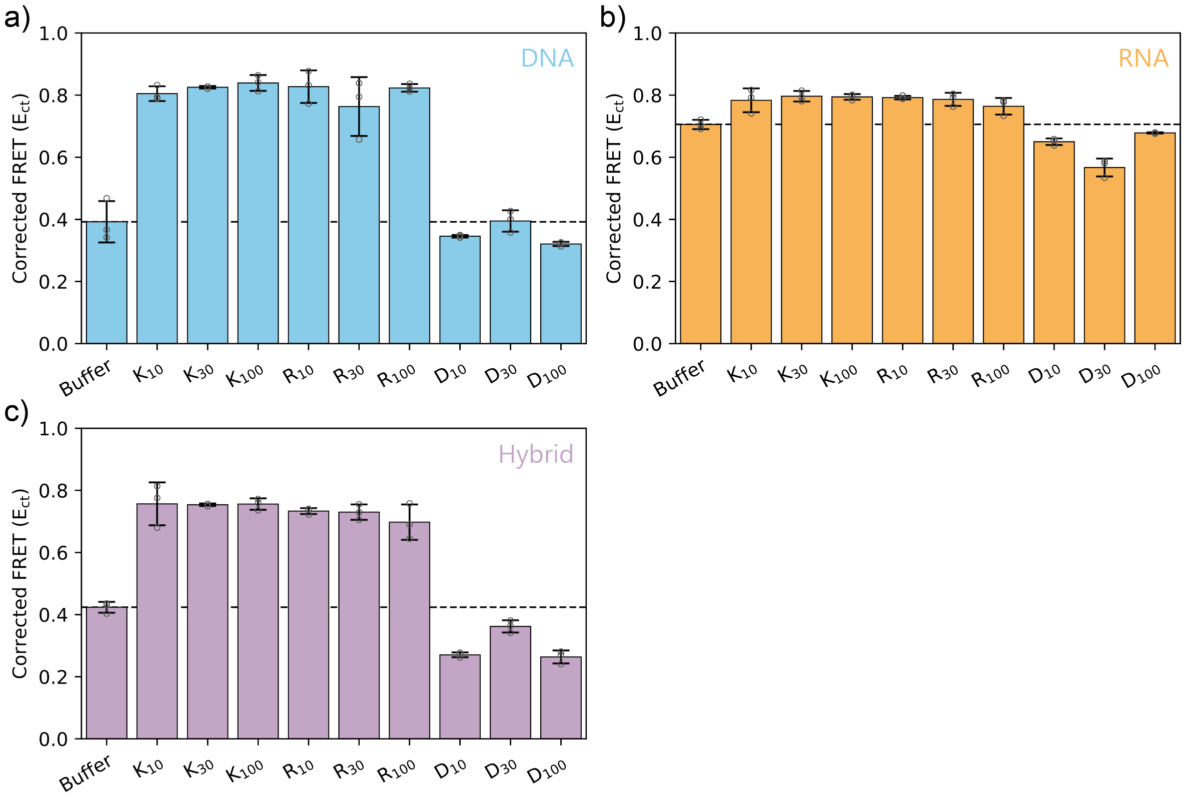


**Supplementary Figure 23**: Cationic peptides in absence of condensates stabilize duplexes. **a-c)** Corrected FRET efficiency in presence of 10 mM peptide but without condensates for **a)** DNA, **b)** RNA and **c)** the DNA-RNA hybrid.

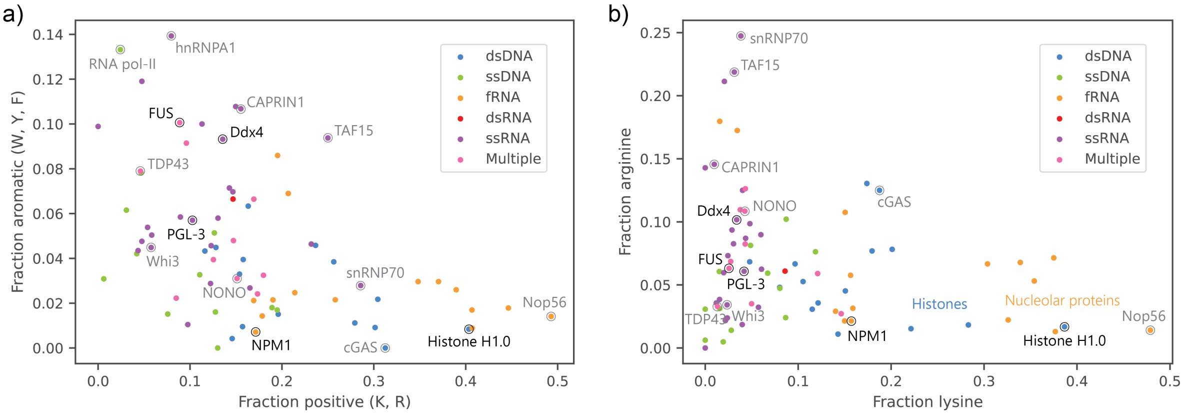


**Supplementary Figure 24:** Fraction of specific amino acids in IDRs of condensate-forming proteins with functions involving specific hybridization states of nucleic acids: **a)** Aromatic versus charged amino acids, **b)** arginine versus lysine.

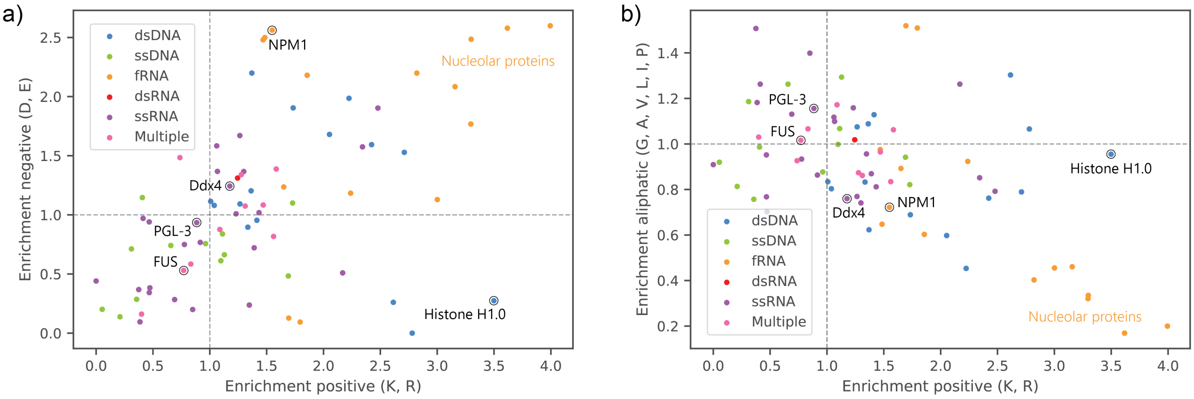


**Supplementary Figure 25:** Relative enrichment of sets of amino acids in IDRs of condensate-forming proteins with functions involving specific hybridization states of nucleic acids, with respect to their average abundance in the respective species: **a)** negative versus positive amino acids and **b)** aliphatic versus positive. The proteins that were used for in vitro reconstitution in this study are highlighted in black.

**Supplementary Table 3:** GIN clusters[19] for the protein condensates that were used in this study.

| Protein | IDR position in AA sequence | GIN cluster |
| --- | --- | --- |
| PGL-3 | 442-473 | 15: T patches |
| | 520-603 | 24: Weak negative charge |
| | 604-693 | 28: High aromatic fraction, specifically Ys |
| Ddx4 | 0-257 | 9: Blocks of positive & negative residues |
| NPM1 | 116-262 | 7: D/E tracts |
| FUS | 0-286 | 28: High aromatic fraction, specifically Ys |
| | 368-432 | 0: Blocks of G and polar residues |
| | 437-526 | 0: Blocks of G and polar residues |
| Histone H1.0 | 82-194 | 23: K blocks |
| Histone H1.4 | 0-48 | 20: A blocks |
| | 82-219 | 23: K blocks |

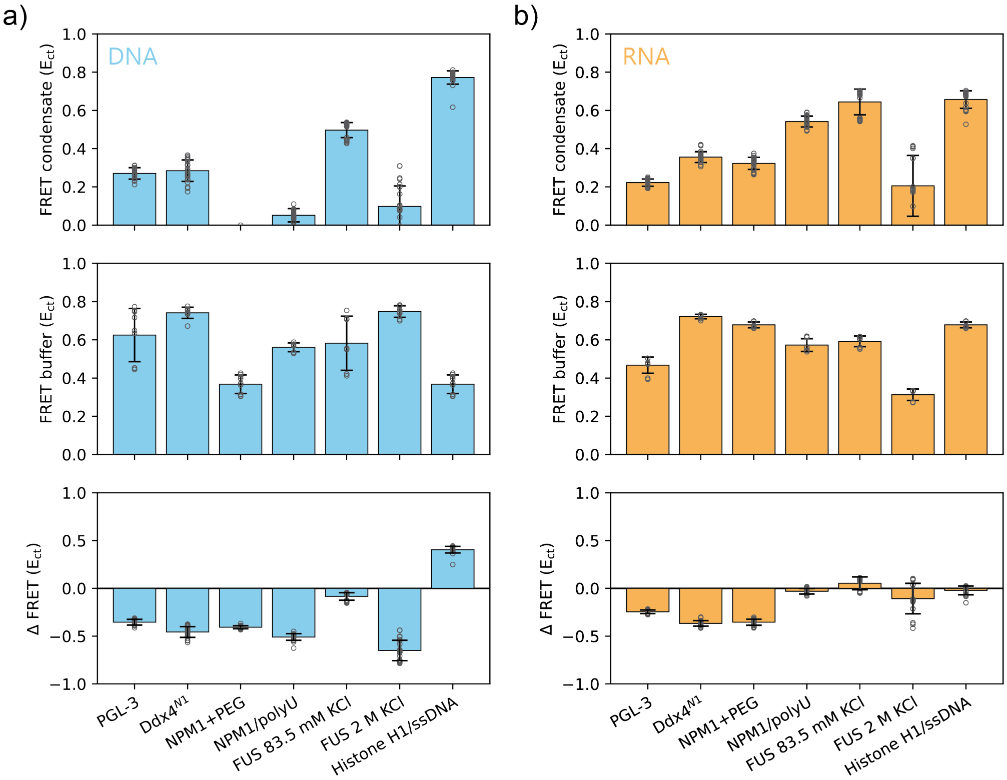



**Supplementary Figure 26:** FRET of **a)** DNA and **b)** RNA 10-mer in in vitro reconstituted biomolecular condensates. Top: corrected FRET efficiencies inside condensates, middle: corrected FRET efficiencies in buffer, bottom: difference in corrected FRET (ΔFRET) between the condensate phase and buffer.

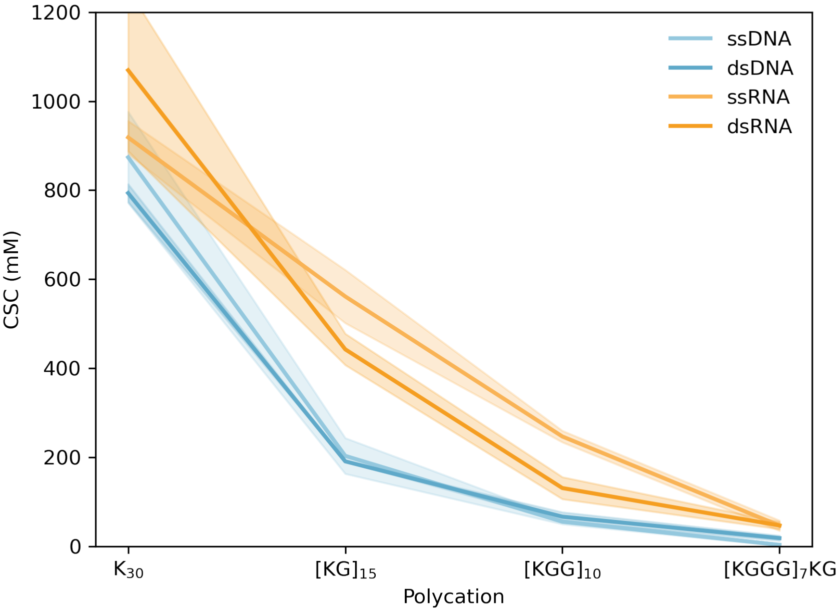



**Supplementary Figure 27:** Critical salt concentration (CSC) of heterotypic condensates made with different lysine-rich peptides and ss/ds DNA and RNA. Both ssRNA and dsRNA are consistently more prone to phase separate with lysine-rich peptides than ssDNA or dsDNA.
